# *Liana*: A fast and flexible machine learning framework for estimating genome-wide genealogies using wavelets and graph convolution

**DOI:** 10.64898/2026.12.24.776674

**Authors:** Dylan D. Ray, Daniel R. Schrider

## Abstract

Inferring the coalescence and recombination history of a sample of genome sequences has become a major goal for the field of population genetics. Methods tackling this problem produce possible evolutionary histories that are consistent with the input genotype data, and also can deliver an astounding degree of data compression. In this work, we present *Liana*, the first deep learning method for inferring the marginal tree sequence across a recombining chromosome when given a sample of haplotypes. Simulated binary alignments are first transformed using the continuous wavelet transform before being fed to a neural network that combines 1D convolutions across a sequence with graph convolutions over the sample accomplished via k-nearest-neighbor graphs at each site. The output is a hyperbolic embedding for each individual at each site such that the distance between any two haploids’ embedded points approximates the time to their most recent common ancestor. The model is trained to minimize the error in these evolutionary distances via gradient descent. As opposed to likelihood methods based on the neutral coalescent, *Liana* supports missing data and more flexible prior distributions (e.g. natural selection). We test and compare *Liana* for a variety of population genetic scenarios and apply it to a sample of *Drosophila melanogaster* genome sequences. We show that *Liana* outperforms existing methods in terms of the marginal tree topology, coalescent times between pairs of samples, and the location of recombination breakpoints. While *Liana* is currently not able to support massive population samples, it serves as a demonstration of the potential for machine learning methods for more accurate inference of genome-wide genealogies.

## 1 INTRODUCTION

The development of accurate and efficient computational inference methods has been a major direction of population genetic research over the last several decades. While many inference tasks are highly challenging, methodological advances have continually improved power. The availability of larger and larger genomic data sets has enabled further improvement in the granularity of evolutionary inferences. For example, very complex demographic models can now be estimated from modern population genomic data sets that contain large numbers of individuals and/or many different subpopulations experiencing gene flow (e.g. [1]–[3]). In addition to analyzing larger data sets with more sophisticated methods, using alternative representations of genetic variation data could also prove beneficial.

In this vein, an increasingly popular approach for making evolutionary inferences from large population genomic samples is to first infer the sample’s ancestral recombination graph, or ARG [4]–[6]. The ARG is a graphical representation of the entire history of coalescent and recombination events along a chromosome for a sample [7]. A similar but less complete representation of this information is the sequence of marginal genealogical trees along the chromosome, with each change in tree size or topology corresponding to a recombination event. Numerous methods have therefore been devised for inferring ARGs or the sequence of marginal trees. The first of these was ARGweaver [8], which uses a Markov chain Monte Carlo (MCMC) algorithm to iteratively “thread” new lineages into an existing ARG. While ARGweaver allowed for Bayesian posterior sampling of full ARGs, its computational cost largely restricts its application to small sample sizes. More tractable methods have since been designed. One example is Relate [9], which uses a modified version of Li and Stephens’ copying model [10] to efficiently calculate a sequence of distance matrices for all pairs of genomes which are then used to construct local genealogies. Another is tsinfer [11], which uses a heuristic algorithm to infer the ancestral haplotypes along the chromosome and then model each observed genome as a mosaic copy of these ancestral haplotypes, from which a tree sequence emerges. A more recent innovation comes in the form of the Bayesian method SINGER [12], which, by performing more rapid threading than ARGweaver, is able to efficiently sample the posterior distribution of ARGs given the input data. Numerous other methods for inferring ARGs or similar information exist [13]–[16], and these approaches have been reviewed in [4]–[6]. In spite of these advances, ARG-estimation remains highly challenging in part due to the massive state space of possible ARGs and the sparsity of informative signal. For example, in humans there is on average ~1 polymorphism for each historical recombination breakpoint. Thus the accuracy of inferred ARGs/marginal trees is limited [12], [15], [17], [18].

Despite the fact that they will contain many errors, inferred ARGs still give us a representation of the possible evolutionary histories that could have produced the observed data. This is appealing because this may make it easier to extract evidence of past evolutionary events (e.g. demographic changes, adaptations, etc.). Indeed, methods using ARGs or marginal tree sequences have shown promise on several inference problems [19]–[24]. For example, Whitehouse et al. [19] showed that for several population genetic inference tasks a deep neural network trained to take a marginal tree sequence as its input matched the performance of a neural network acting directly on the underlying genotype matrix, and for the problem of detecting recent positive selection the tree-based network’s performance was far superior. This suggests the possibility that accuracy on a host of downstream inference tasks could be improved if we could more accurately and efficiently infer these genealogical histories. At the very least, ARGs and marginal tree sequences afford us a highly compressed representation of our data: by placing mutations on the branches of the graph/trees, we can represent the full complement of genetic diversity in a population sample in a manner that takes up far less storage space than directly recording individual genotypes [25]. Thus, ARG-based tools could make evolutionary inference more tractable both in terms of data storage and computational speed.

In addition to the likelihood- and heuristic-based methods such as those mentioned above, the development of likelihood-free supervised machine learning methods has become an important direction in several areas of population genetic inference. For example, methods using deep neural networks have proved effective for various tasks, including detecting selective sweeps [26]–[30], demographic inference [26], [27], [31]–[34], uncovering introgression [27], [35], [36], estimating recombination rates [27], [37], [38], inferring the geographic origin of genomic samples [39], and more. This raises the question of whether modern machine learning tools can prove effective at inferring ARGs or tree sequences as well. Such methods have already proved valuable for phylogenetic inference [40], [41], including a recent method that projects genomic sequences to a latent space where their distances are proportional to their distance in the true phylogenetic tree [42], [43].

In this study, we adopt a similar approach for inferring the marginal sequence of genealogical trees along a recombining chromosome. Briefly, this method, dubbed *Liana*, applies a continuous wavelet transform (CWT) to the input genotypes before using a deep neural network to obtain evolutionary distances between each pair of genomes at each site in the genome. The resulting distances are then used to reconstruct a marginal tree sequence along the chromosome. Using simulations, we show that *Liana* is more accurate than existing methods in terms of inferred tree topologies, coalescence times between individuals, and the number and locations of recombination breakpoints along the chromosome. As an empirical proof of concept, we apply *Liana* to a set of *Drosophila melanogaster* genomes and use the resulting trees to infer historical coalescent-effective population sizes, obtaining results similar to previous studies.

## 2 METHODS

### 2.1 Overview of *Liana*

*Liana* uses a neural network to facilitate the estimation of a distance matrix between each genome in the sample at each site in the genome. The rationale for this is that any labeled ranked tree can be bijectively transformed into a symmetric distance matrix. This can be done by considering each pair of labeled leaf nodes *i, j* and setting their entry in the distance matrix *D*[*i, j*] to be twice the time to their most recent common ancestor (TMRCA) at the given site (equal to the patristic distance, in the case of an ultrametric tree). So long as this distance matrix is accurate, the correct tree can be reconstructed via hierarchical clustering [44]. For each haplotype at each site our method attempts to find an embedding or vector in Minkowski space (described below) such that the Lorentz distance between any pair of vectors is equal to twice the TMRCA. We then use our prediction to reconstruct the topology and conglomerate trees at adjacent sites with the same topology by averaging their branch lengths together which gives our algorithm’s final prediction.

To estimate these distance matrices, *Liana*’s neural network must implicitly recover patterns of shared ancestry among individuals in the sample. Shared ancestry manifests as extensive Identity by Descent (IBD) tracts spanning long genomic distances, but standard small-filter convolutions lack the ability to aggregate information across very large regions (i.e. their “receptive field” is too narrow). Therefore, massive convolutional filters are required to capture this multi-scale, long-range genomic context efficiently. Traditional methods for optimizing such filters, such as supervised gradient descent, are intractable due to their size, and so we turned to the continuous wavelet transform—described in greater detail below—to represent our input sequences. By employing fixed, multi-scale wavelets as massive convolutional filters, we eliminate the need for iterative optimization while maintaining the ability to capture both local and genome-wide structural signals that are informative about the ARG underlying a sample. Specifically, computing the CWT across a bank of log-spaced scales gives each site for every haplotype a multi-scale representation of its surrounding allelic pattern, at both local and long-range chromosomal distances. These coefficients are stacked alongside the binary alignment and inter-SNP distances as input channels to the U-Net, where 1D convolutions and KNN graph attention layers compare wavelet profiles across haplotypes to embed each sample in a latent space that facilitates the accurate prediction of pairwise TMRCAs (described in the next section).

In addition to our use of Minkowski space and the continuous wavelet transform, another innovation of our method is the arrangement of sequence in the input to the neural network. Typical neural networks apply tensor convolutions directly to the input. Because the order of sequences (or in our case, the wavelet representation thereof) within a population sample is not meaningful, there isn’t an obvious way to apply supervised convolution across individuals. In *introUNet* [36], we addressed this via seriation or ordering haploids according to a fixed distance metric and sorting algorithm. Chan et al. [37] instead used the approach of designing a permutation-invariant network architecture, such that the order of sequences in the input matrix does not affect the output. In this work, we develop a new permutation-invariant architecture that uses 1D convolutional filters across individual chromosomes (standard convolution over sites), and then constructs nearest neighbor graphs (KNN graphs) between each chromosome at each site before applying a graph convolution operator (convolution over the sample). We give a more detailed description of graph convolution in Appendix A, but briefly it allows convolution between similar elements in an unordered set by defining neighborhoods via some pairwise distance measure. As a preliminary to fully presenting our deep-learning model we give an overview of wavelets and graph convolution, but first we describe the embedding space that we ultimately use to estimate evolutionary distances between individuals at each site.

### 2.2 Minkowski space and tree embeddings

The ultimate goal of our neural network is to project, for each site, the population genetic sample down to a space that captures their evolutionary distances. For this, we embed haplotypes onto the upper sheet of the *d*-dimensional hyperboloid *ℋ*^*d*^ in Minkowski space ℝ^1,*d*^, defined as the set of points *x* = (*x*_0_, *x*_1_, …, *x*_*d*_) satisfying 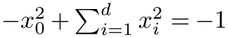 with *x*_0_ > 0. Panel A of Figure 1 shows 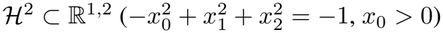 along with a representation of a 3-leaf binary tree where each leaf node is mapped to a coordinate on the hyperbolic sheet.

**Figure 1:**
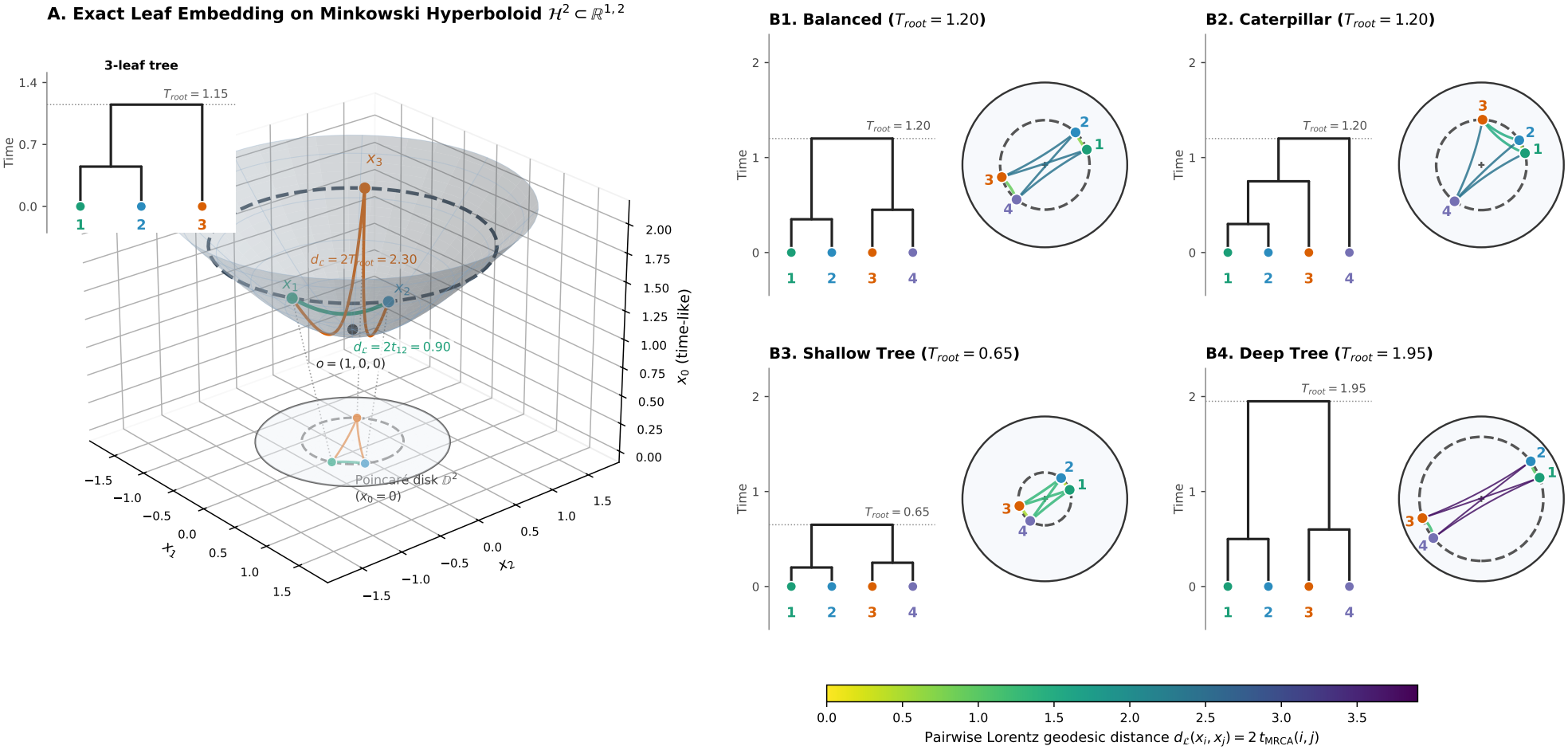
Leaf embeddings of ultrametric coalescent trees in Minkowski space. **(A)** Exact isometric embedding of a 3-leaf ultrametric binary tree (*t*_12_ = 0.45, *T*_root_ = 1.15) onto the upper sheet of the 2D Minkowski hyperboloid *ℋ* ^2^ ⊂ R^1,2^ computed via eigendecomposition of the hyperbolic Gram matrix *G* = −cosh(*D*). All leaves lie on a constant-radius hyperbolic sphere *x*_0_ = cosh(*R*) centered at the origin *o* = (1, 0, 0), with geodesic arc lengths *d*_*L*_(*x*_*i*_, *x*_*j*_) = 2*t*_MRCA_(*x*_*i*_, *x*_*j*_); dotted lines show the stereographic projection onto the Poincaré disk D^2^ at *x*_0_ = 0. **(B1–B4)** Four contrasting 4-leaf ultrametric trees paired with their Poincaré disk embeddings (dashed circle indicates the constant-radius ultrametric ring; geodesic arcs are colored by pairwise Lorentz distance 2*t*_MRCA_), illustrating balanced vs. caterpillar topologies (**B1, B2**) and how shallower or deeper *T*_root_ contracts or expands the hyperbolic leaf sphere (**B3, B4**).

For any two points *x* and *y* on this hyperboloid, the Lorentz inner product is defined as 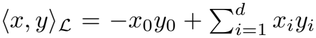. The Lorentz distance is derived directly from this inner product using the inverse hyperbolic cosine:

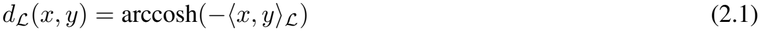

The utility of hyperbolic geometry for hierarchical data rests on the principle that, unlike in Euclidean space, trees can be embedded (i.e., leaf nodes mapped to unique points) in low-dimensional hyperbolic spaces with arbitrarily small distortion (meaning that the difference between *d*_*ℒ*_(*x*_*i*_, *x*_*j*_) and 2*t*_MRCA_(*i, j*) is minimal). Specifically, Sarkar provided a foundational combinatorial construction proving that any tree can be represented as embedded vertices in the 2D hyperbolic plane. He demonstrated that for any given *ϵ*, a weighted tree can be embedded such that the distance distortion between non-adjacent vertices is bounded strictly below a (1 + *ϵ*) factor, preserving both the topology and the original weights [45]. Building upon this combinatorial approach, Sala et al. proved that for a desired level of numerical precision, the necessary size of the embedding dimension scales linearly with the longest path of the tree [46].

When mapping a coalescent tree into *ℋ*^*n−*1^ ⊂ ℝ^1,*n−*1^ using the exact isometric constraint *d*_*ℒ*_(*x*_*i*_, *x*_*j*_) = 2*t*_MRCA_(*i, j*), the hyperbolic radius *R* of the leaf embedding centered at the origin *o* = (1, 0, …, 0) is governed by the deepest coalescent event *T*_root_. Because the tree is ultrametric, all *n* leaves reside on a constant-radius hyperbolic sphere *x*_0_ = cosh(*R*) with 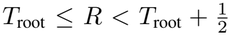 ln 2 (equality holding for *n* = 2). Under the standard neutral Kingman coalescent [47], the expected total time to the most recent common ancestor is 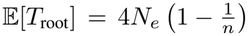, where *N*_*e*_ is the diploid effective population size. Therefore, under neutrality, the expected hyperbolic radius of the entire tree embedding remains finite and asymptotes (near 4*N*_*e*_) as the sample size *n* approaches infinity.

Any rooted weighted binary tree with *n* leaves can be embedded exactly in Minkowski ℝ^1,*n−*1^; we present a formal proof of this in Appendix B. Thus, given the absence of distortion, a space that grows linearly in dimensionality with present day sample size but which asymptotes at a finite volume, we chose to embed our sample in Minkowski ℝ^1,*n−*1^ space for each segregating site in our input (Figure 1).

### 2.3 The continuous wavelet transform and its computation

The CWT is a mathematical tool used for analyzing sequences by examining their frequency content at different points in time (or along a given axis) [48]. It is similar to the Fourier transform, but instead of modeling the signal as made of constant, unchanging sine waves, it allows the underlying frequencies to shift and evolve over time (example in Figure 2). Wavelet analysis has found applications in modeling a variety of signals across many domains including image and audio compression, electro-cardiogram diagnostics, and seismology [49]–[53].

**Figure 2:**
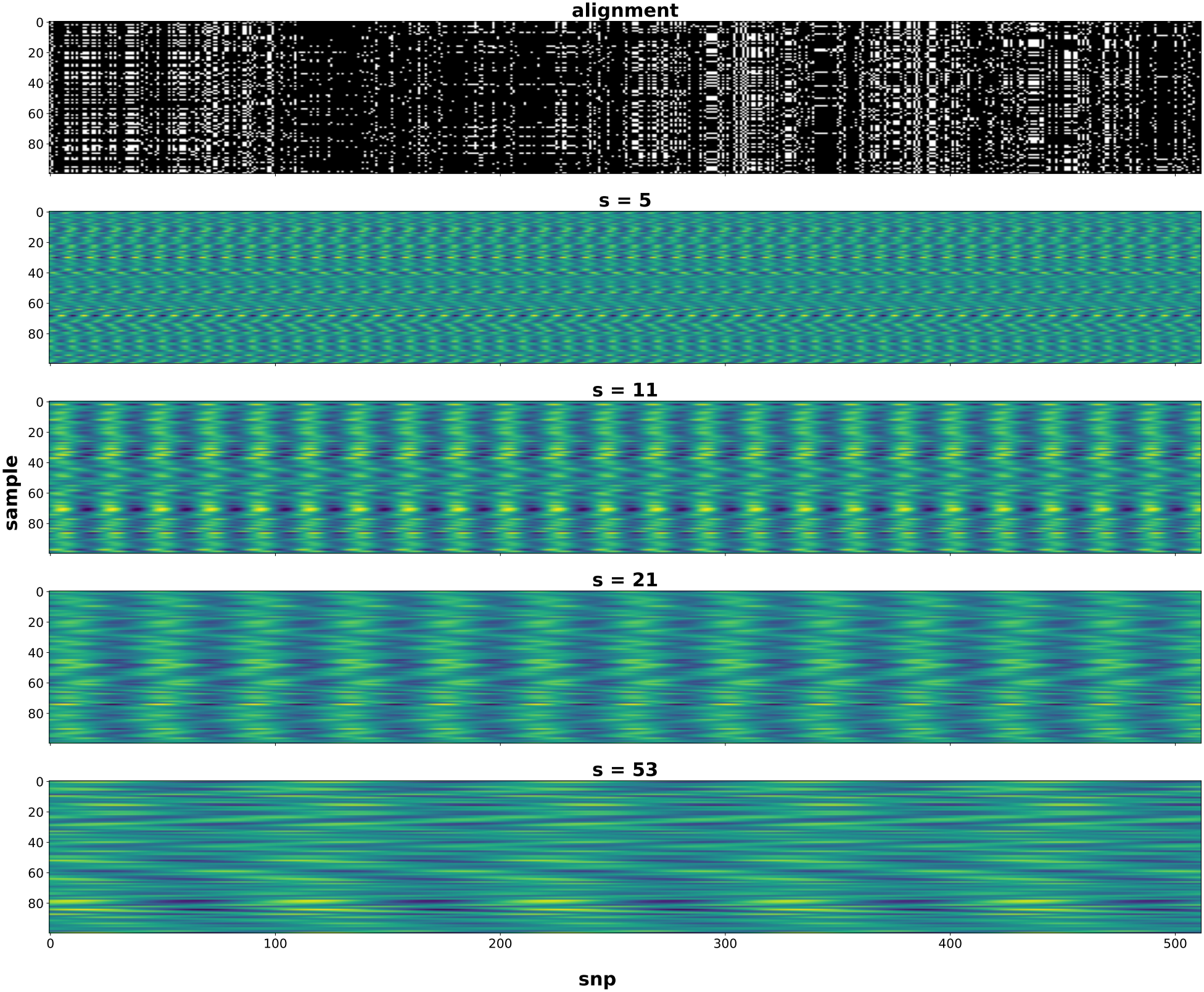
A simulated binary population genetic alignment and real continuous wavelet coefficients obtained by convolving each row with the Shannon wavelet at various scales *s*. Note that certain pairs of haplotypes are heavily correlated or synchronized with respect to the corresponding wavelet coefficient at certain scales and not at others. The rows of the alignment are ordered arbitrarily and each row’s wavelet transform is computed independently.

The real continuous wavelet transform can be written as:

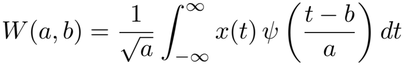

where *W* (*a, b*) represents the continuous wavelet transform coefficients for the input time-domain signal *x*(*t*) analyzed using the mother wavelet *Ψ*(*t*), a localized, zero-mean template waveform whose shape defines the local patterns detected in the signal and from which all scaled and shifted wavelets are generated. The parameter *a* is the scale variable that dilates or compresses the wavelet to capture low- or high-frequency information, respectively. The translation parameter *b* dictates the position of the wavelet as it shifts along the time axis, and the term 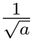 is an energy normalization factor, where the energy of the mother wavelet is its integrated squared amplitude 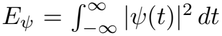. Including 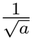 ensures that the scaled wavelet 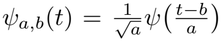 retains the same energy *E*_*Ψ*_ at every scale *a*, keeping wavelet coefficients directly comparable across narrow and wide scales.

### 2.4 Architecture and training

As illustrated in Figure 3, the input to our network is a 3D tensor of shape *S* + 2 channels × *n* samples × *L* segregating sites. The first channel (channel 0) encodes the allelic states (0 for minor allele, 1 for major, and 0.5 if the entry is missing) for each haploid genome at each polymorphic site. Channels 1 through *S* contain each of the standardized continuous wavelet transform coefficients across *S* log-spaced scales computed independently along each haploid genome’s row of the alignment. The last channel (channel *S* +1) contains the relative inter-SNP genomic distances Δpos_*ℓ*_ = pos_*ℓ*+1_ − pos_*ℓ*_ (with positions normalized to [0, 1] across the window and a trailing zero appended for the final site). These distances are scaled by Watterson’s harmonic number 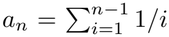 [54] so that under the standard neutral model the expected inter-SNP spacing remains invariant with respect to sample size *n*. This full channel is formed by repeating this vector *n* times, once for each haploid genome in the sample. The continuous wavelet transform is computed using all sites from the simulated alignment, but during training and evaluation/inference only a window with a fixed number of segregating sites is used.

**Figure 3:**
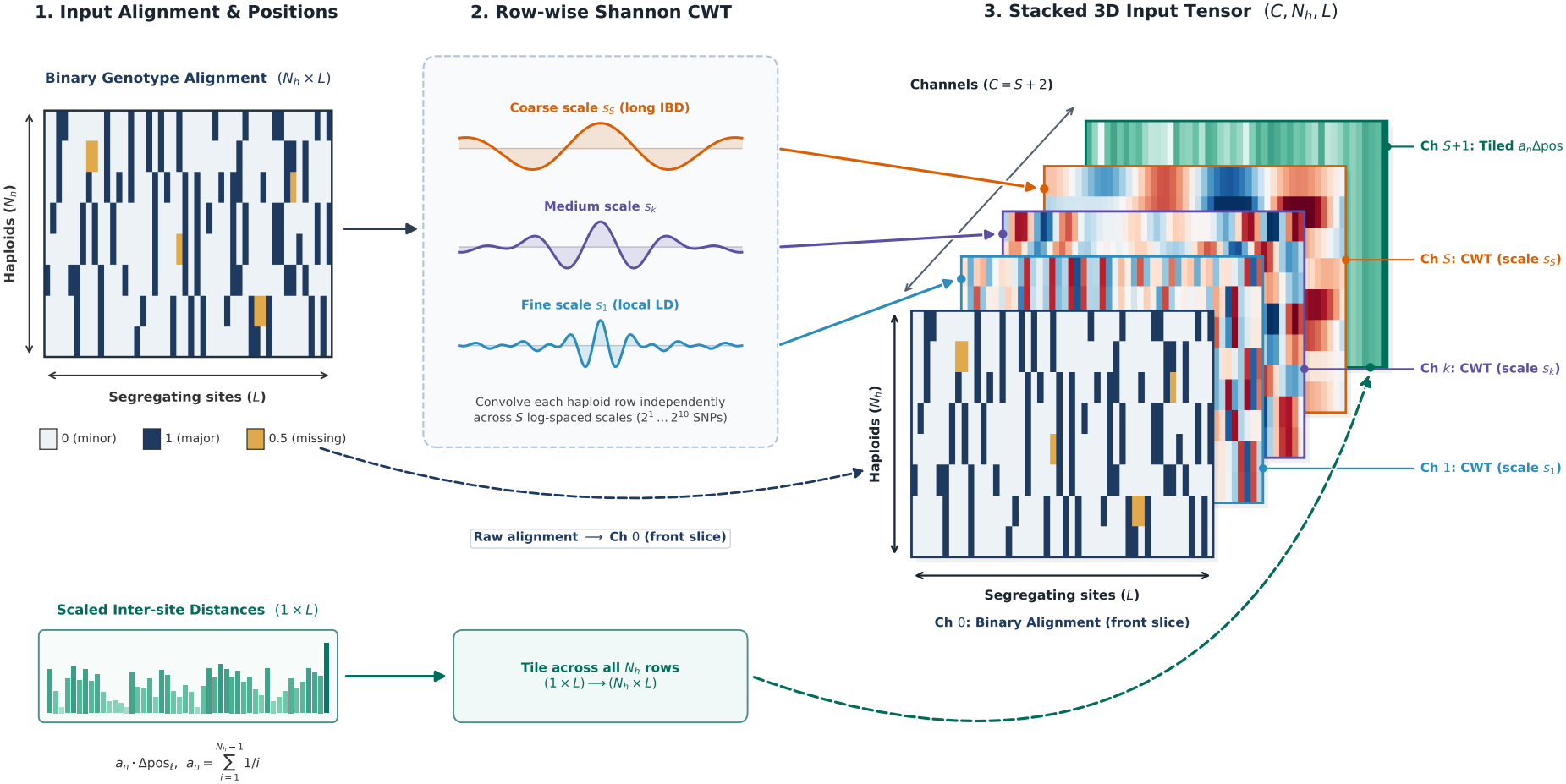
**Schematic of *Liana*’s 3D input tensor** (*C, N*_*h*_, *L*). **(1)** Raw input consists of a binary genotype alignment of *N*_*h*_ haploid genomes across *L* segregating sites (0 = minor allele, 1 = major allele, 0.5 = missing data) together with a 1D vector of Watterson-scaled inter-site genomic distances *a*_*n*_ · Δpos_*ℓ*_. **(2)** Each haploid row is convolved independently with real Shannon wavelets across *S* log-spaced scales (2^1^ … 2^10^ SNPs), while the 1D position vector is tiled across all *N*_*h*_ rows. **(3)** The resulting *S* standardized wavelet maps are stacked along the channel axis between the raw alignment (Channel 0) and the tiled inter-site distance map (Channel *S* + 1) to form the final (*C* = *S* + 2, *N*_*h*_, *L*) input tensor.

As shown in Figure 4, this input tensor is transformed via a U-Net backbone [55] which applies 1D convolutions over sites and `GATv2Conv` operations [56] over haploid samples at each site using *K*-nearest-neighbor (KNN) graphs. Each graph block is further augmented with a lightweight, permutation-equivariant global multi-head self-attention layer (4 heads, bottleneck dimension 64, gated by a learnable zero-initialized residual scalar) over the haplotype axis so that distant clades can communicate even when the sample size exceeds *K*. This is done on multiple spatial scales via upsampling and downsampling across sites. The resulting high-dimensional embedding for each haplotype at each site is passed to a bidirectional LSTM [57], [58] that sweeps across the *n* haplotypes at each site *ℓ* in both directions. This allows each haplotype’s representation to integrate sample-wide context (and, when haplotypes are ordered by subpopulation in multi-population priors, enables the recurrent state to distinguish subpopulation membership and shared ancestry across populations). The LSTM is then followed by an MLP that maps each haplotype to its final Lorentz embedding *x*_*i*_(*ℓ*).

**Figure 4:**
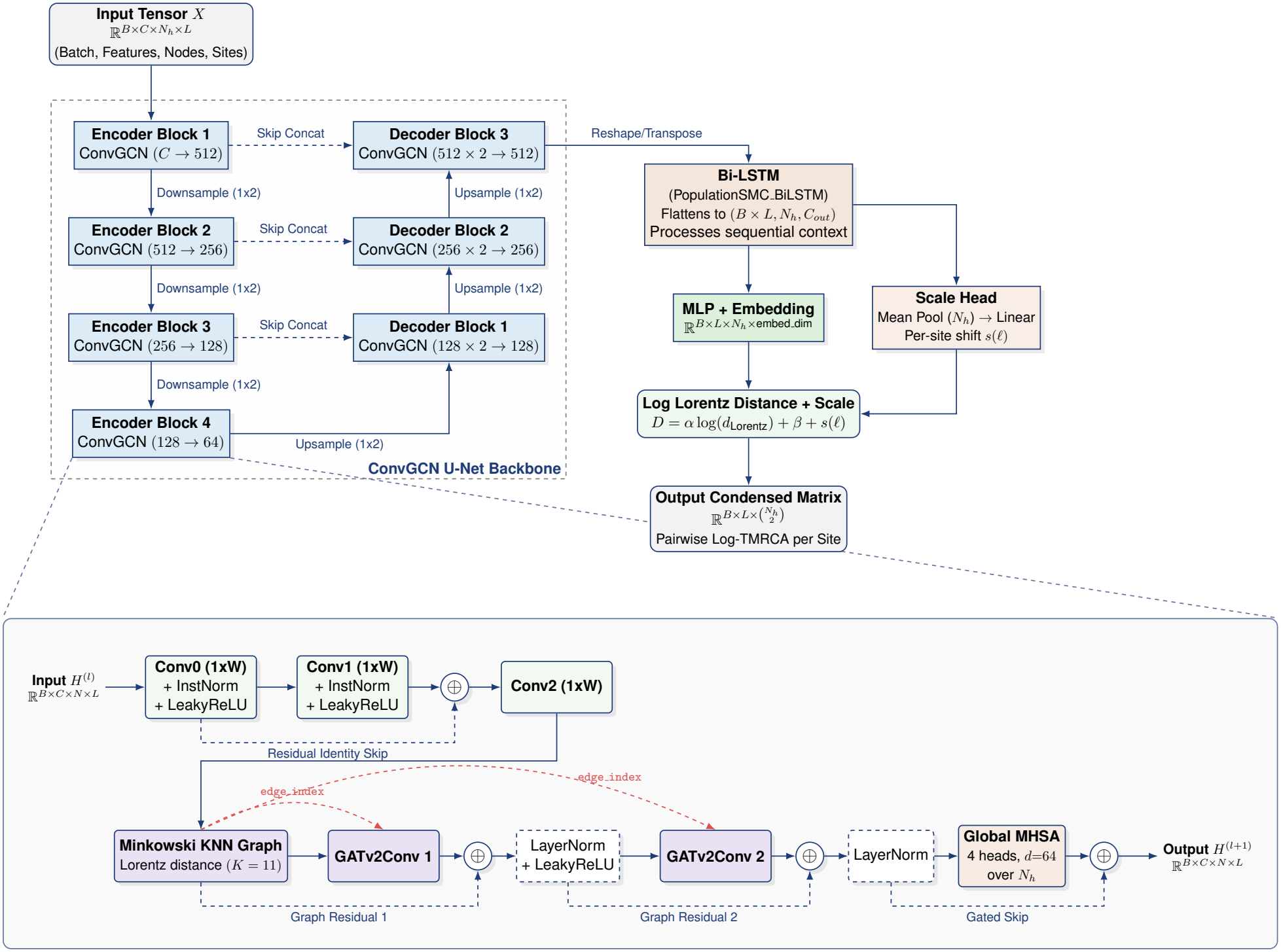
Model Architecture. **Top:** After being transformed via the `ConvGCN` U-Net backbone, site-wise features are fed through a bi-directional LSTM and projected into Minkowski space via an MLP. The log Lorentz pairwise distance between each haploid at each site is linearly scaled by learnable parameters *α* and *β* and shifted by a permutation-invariant per-site log-scale head *s*(*ℓ*) (mean-pooled over *N*_*h*_) to decouple overall tree height from relative hyperbolic tree shape. **Bottom (ConvGCNBlock):** Each `ConvGCN` block decouples feature extraction into a `ResConvBlock` of 1 × *W* convolutions (kernel width *W* = 3 along the segregating-sites axis, operating over sites for each sample independently), followed by a `GCNBlock` with residual addition and LayerNorm that constructs a *K*-nearest neighbors graph over the sample nodes (*N*_*h*_) at each site for two `GATv2Conv` layers, augmented by a lightweight gated global multi-head self-attention layer (`Global MHSA`, 4 heads, *d* = 64) over *N*_*h*_ to bridge clades disconnected in the KNN graph.

From these embeddings we compute the predicted log pairwise TMRCA between haplotypes *i* and *j* at site *ℓ* as 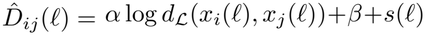, where *α* and *β* are global learnable scalars and *s*(*ℓ*) is a single per-site scalar predicted by a linear layer (a “scale head”) applied to the mean of the *n* LSTM haplotype representations at site *ℓ* (ensuring invariance to haplotype ordering). Because 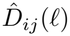 is predicted in log space, adding the same shift *s*(*ℓ*) to every pair (*i, j*) multiplies all pairwise TMRCAs at site *ℓ* by *e*^*s*(*ℓ*)^—uniformly rescaling the overall height of the local tree without altering its topology or relative branch-length ratios. This lets the hyperbolic embeddings *x*_*i*_(*ℓ*) focus on representing relative tree shape within a numerically stable region of the hyperboloid, while *s*(*ℓ*) absorbs site-to-site variation in absolute tree height. The model uses convolutions and transpose convolutions to accomplish down and upsampling (both with a factor of 2) across the sites dimension. Because 3 downsampling operations are performed by the network, it requires a window size that is a multiple of 8.

We use the Adam optimizer [59] with default settings (*β*_1_ = 0.9, *β*_2_ = 0.999, *ϵ* = 10^−8^) and a learning rate of 1e-4. Batches were comprised of 12 windows each containing 512 SNPs. To promote generalization across sample sizes, training supports sampling a variable number of haplotypes per batch (drawn uniformly between a specified minimum *n*_min_ and maximum *n*_max_), while holding validation fixed to the first *n*_max_ haplotypes of each simulated alignment so that validation loss is directly comparable across epochs.

### 2.5 Simulations for training and testing *Liana*

#### 2.5.1 Test scenarios and prior specification

We simulate various demographic models to test our method’s flexibility and sensitivity to misspecification. Unless otherwise noted, for all test scenarios we use mutation and recombination rates similar to those in humans: *µ* = 1.5×10^−8^, *r* = 1 × 10^−8^ events per base pair per generation, respectively. To perform the simulations, we use *msprime* [60] and *tskit* [61], the latter of which outputs the underlying ARG and marginal tree sequence in a manner that can easily be incorporated into our pipeline for training and benchmarking.

For our prior distribution of demographic histories, we generate random effective population size histories *N* (*t*) that are constrained by a target number of expected segregating sites (SNPs), denoted as *S*_*target*_ and a minimum and maximum *N* (*N*_*min*_ and *N*_*max*_ respectively). We accomplish this by modeling population size changes in log-space, drawing an unscaled population size trajectory *y*(*t*), which, to avoid flat clipping artifacts, is passed through a logistic sigmoid function *σ*(*·*). This function includes a scalar shift ln(*c*) which we calculate to anchor the total coalescent intensity as described below. With the inclusion of this sigmoid shift, our population size history becomes:

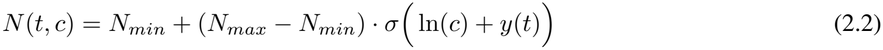

The cumulative coalescent intensity Λ(*t, c*) is the integral of the inverse scaled population size:

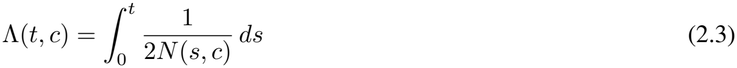

Let *A*_*n*_(*τ*) represent the expected number of surviving lineages (prior to reaching the MRCA) for a sample of size *n* at coalescent intensity *τ*, derived from the standard Kingman coalescent. Specifically, let *P*_*k*_(*τ*) denote the probability that exactly *k* ∈ {2, …, *n*} lineages remain at coalescent time *τ*, initialized with *P*_*n*_(0) = 1 and *P*_*k*_(0) = 0 for *k* < *n*. Under the Kingman coalescent, these probabilities evolve according to the Kolmogorov forward ordinary differential equations:

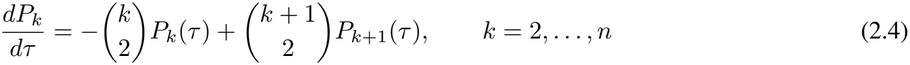

with *P*_*n*+1_(*τ*) ≡ 0. We solve this system numerically over *τ* ∈ [0, 15] using *scipy*’s backward differentiation formula (BDF) ODE solver [62], compute 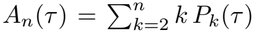, and fit a cubic spline interpolant over *τ* for fast evaluation during root-finding. The expected total branch length of the multi-lineage tree in time is:

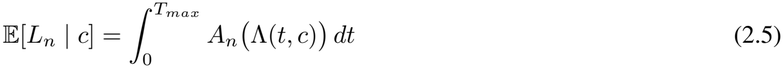

Under the infinite sites model, the expected number of SNPs for a sequence of length *L*_*seq*_ and per-base mutation rate *µ* is strictly proportional to the expected total branch length:

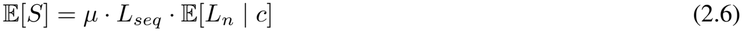

To standardize the demography, we define an objective function *f* (*c*) = E[*S*] − *S*_*target*_ and use an iterative root-finding algorithm, *scipy*’s implementation of Brent’s method [63], to solve for the unique shift ln(*c*^∗^) such that *f* (*c*^∗^) = 0. The final demographic prior is then *N* (*t, c*^∗^). For our neutral test scenarios, we draw *S*_*target*_ from a uniform distribution *U* (12, 000, 24, 000) and set *N*_*min*_ = 5 × 10^3^ and *N*_*max*_ = 1 × 10^5^.

We specify the prior on *y*(*t*) using a sum of Chebyshev polynomials of the first kind *T*_*j*_(*x*). Chebyshev polynomials provide an orthogonal basis strictly bounded on [−1, 1], and with a small set of coefficients can represent diverse, smooth demographic trajectories (including multiple bottlenecks, expansions, and plateaus; Figure 5). Time in generations *t* ∈ [0, *T*_*max*_] is mapped to the standard domain *x* ∈ [−1, 1], and the raw log-shape profile *y*(*t*) is generated as:

**Figure 5:**
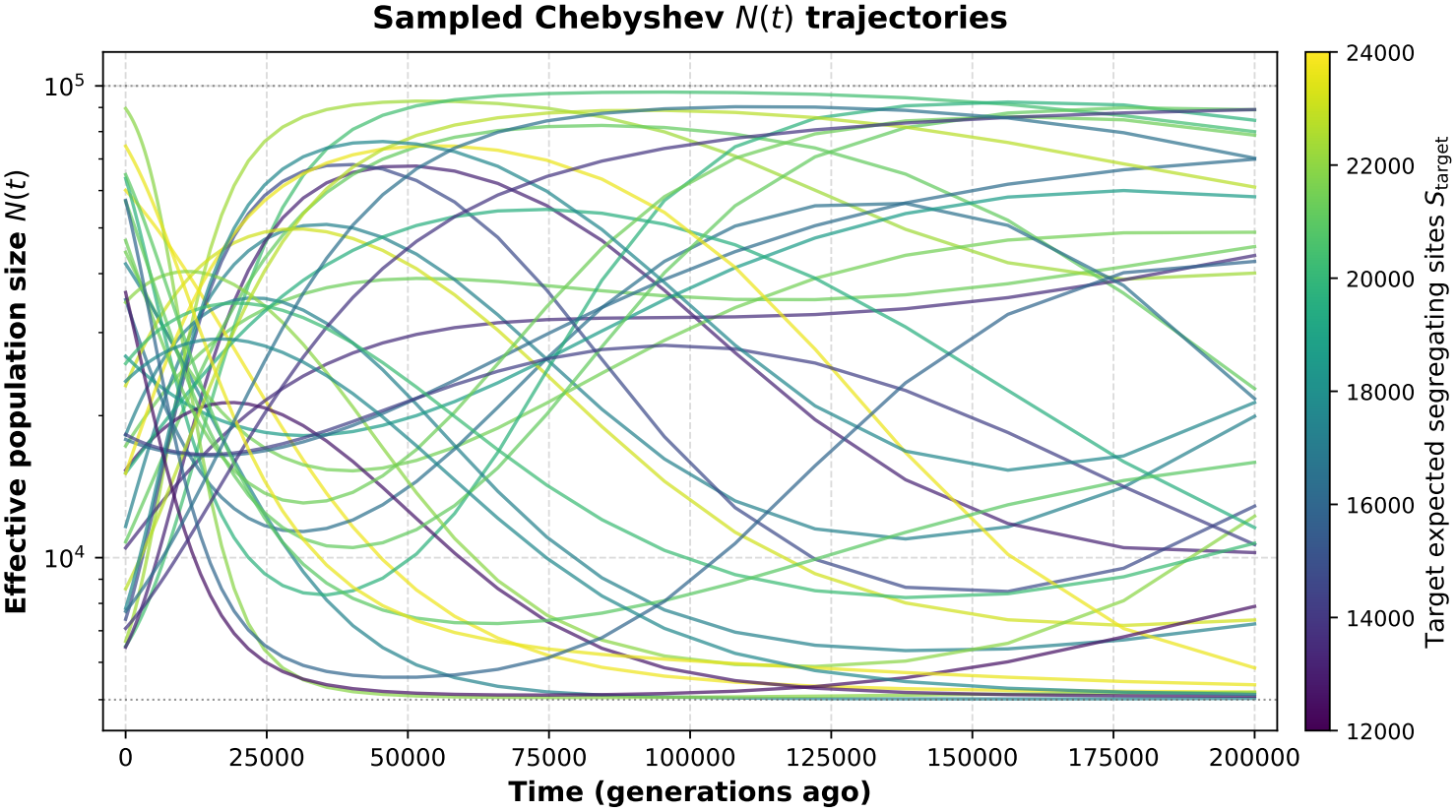
Sampled *N* (*t*) trajectories generated from the Chebyshev polynomial prior (*N*_*min*_ = 5× 10^3^, *N*_*max*_ = 10^5^, volatility *v* = 2.0), colored by their target expected number of segregating sites *S*_*target*_ ~ *U* (12, 000, 24, 000) under the neutral coalescent with recombination.

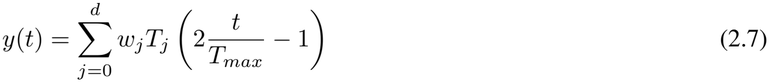

where the weights *w*_*j*_ are drawn from a normal distribution with decaying variance to ensure smoothness: 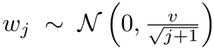, and *v* is a volatility scalar. Note that *d*, or the max degree of polynomials used to model *y*, along with the volatility scalar, bounds the second derivative of drawn trajectories. Keeping *d* small therefore prevents extremely high-frequency oscillations in effective population size from being incorporated into *y*(*t*).

To evaluate performance under positive selection, we additionally simulated selective sweeps using *discoal* [64] with a simulated chromosome length of *L* = 2.5 × 10^6^ bp, and with a Chebyshev demographic prior (*S*_*target*_ ~ *U* (12, 000, 24, 000), *v* = 2.0, [*N*_*min*_, *N*_*max*_] = [5 × 10^3^, 10^5^]). Each replicate includes a recent selective sweep with selection coefficient *s ~* LogUniform(10^−4^, 10^−2^) placed at a relative chromosomal position chosen uniformly from the middle 90% of the simulated region. To span hard, soft, and partial/incomplete sweeps, the beneficial allele’s initial frequency at the onset of selection is drawn from *f*_0_ ~ *U* (0, 0.05), its final frequency at sweep termination from *f*_*c*_ ~ *U* (0.5, 1.0). The time of sweep completion (or cessation of selection in the case of partial sweeps) is drawn from *τ ~ U* (0, 0.01) in units of 4*N*_0_ generations (Table 1).

**Table 1:** Summary of simulated demographic scenarios and parameter priors. Neutral, Migration, and Selection scenarios represent generic human-like parameters and share priors on *L, µ, r, N*, and *S*_*target*_, whereas the *D. melanogaster* scenario incorporates mutation and recombination rate priors relevant to that species. The Methods section explains how priors on [*N*_*min*_, *N*_*max*_] correspond to *N* (*t*) trajectories, and how *N* is scaled such that E[*S*] = *S*_*target*_. The Selection scenario was simulated with *discoal* using selection coefficient *s* ~ LogUniform(10^−4^, 10^−2^), sweep location *x* ~ *U* (0.05, 0.95), initial selected allele frequency *f*_0_ ~ *U* (0, 0.05), final sweep frequency *f*_*c*_ ~ *U* (0.5, 1.0), and sweep end time *τ* ~ *U* (0, 0.01) (in 4*N*_0_ generations).

| **Scenario** | *N*(*t*) | **Samples** | *L* **(bp)** | *μ* | *r* | [*N<sub>min</sub>*, *N<sub>max</sub>*] | *S<sub>target</sub>* |
|---|---|---|---|---|---|---|---|
| Neutral (Chebyshev) | Chebyshev | 50 diploids | 2.5 × 10<sup>6</sup> | 1.5 × 10<sup>−8</sup> | 1 × 10<sup>−8</sup> | [5×10<sup>3</sup>, 10<sup>5</sup>] | ∼ *U*(12k, 24k) |
| Migration (pop 1 → 2) | Chebyshev | 25 diploids / pop |  |  |  |  |  |
| Selection (*discoal*) | Chebyshev | 50 diploids |  |  |  |  |  |
| *D. melanogaster* | Chebyshev | 50 haploids | 2.0 × 10<sup>6</sup> | 3.5 × 10<sup>−9</sup> | ∼ *U*(1.5, 3.0) × 10<sup>−8</sup> | [10<sup>5</sup>, 10<sup>7</sup>] | ∼ *U*(4k, 150k) |

#### 2.5.2 *D. melanogaster* prior and training

We sought to apply *Liana* to an empirical dataset to demonstrate the method’s flexibility with regard to missing data and other proclivities of real data that are absent from our simulations. To this end, we chose to analyze haploid chromosomes from phase three of the *Drosophila* Population Genomics Project (DPGP3) [65]. Specifically, we applied our method to 32 haploids across four chromosomes: 2L, 2R, 3L, and 3R. We use a fixed per-base, per-generation mutation rate of *µ* = 3.5 × 10^−9^ [66], [67] and a uniform recombination rate prior of *r* ~ *U* (1.5, 3.0) × 10^−8^ reflecting mean autosomal recombination rate estimates in *D. melanogaster*, although some regions may have substantially higher rates [38], [68], [69]. After converting DPGP3’s FASTA files to standardized VCF v4.2 files [70], we found that between 2.56% and 3.60% of genotypes were missing among the 197 haplotypes sequenced. We provide the assembled alignments as well as the trained inference model as a working example for the method in *Liana*’s GitHub repository. In order to specify the Chebyshev prior on *N*_*e*_(*t*), we compute the number of segregating sites over 2 Mb windows for all four chromosomes and then set our target number of sites to be uniformly distributed over the approximate maximum and minimum number of sites observed. The parameters used are specified in Table 1.

Training was accomplished in essentially the same way as specified for the other test scenarios, but random masking was applied to each window using the missing data present in the four major chromosome arms to which we ultimately applied the method as follows. First, we downsampled simulated alignments from 50 to 32 haplotypes randomly and removed the resulting monomorphic sites. Then, for each simulated replicate, we chose a random contiguous region of 512 SNPs from one of the randomly chosen four major chromosome arms, and applied a mask to the simulated replicate that corresponded to the missing alleles found in the chosen window of the real data. For missing data, we used a value of 0.5 as opposed to 0 for the minor allele and 1 for the major allele. We filter sites that are monomorphic after masking (i.e. all 0 or all 1 when ignoring genotype values of 0.5). Training was done using the weights from the neutral Chebyshev prior as a starting point, but the mean and standard deviations of the input’s wavelet coefficients and the log-TMRCA values were recomputed before training.

### 2.6 Benchmarking performance

We compare the accuracy of our method to two popular ARG estimation routines, Relate [9] and SINGER [12], for each demographic scenario across various sample sizes. We consider error in coalescence times and tree topologies estimated at each segregating site in our simulated alignments, the error in the implied site-pattern distribution (the expected number of mutations shared by each subset of samples, computed from the topologies and branch lengths of each tree in the sequence), and the positional accuracy and count of inferred recombination breakpoints.

For benchmarking coalescence time inference we use the root mean squared error between the sorted log-transformed internal coalescence times of the estimated tree *T*_1_ and the ground-truth tree *T*_2_ (which is equivalent to the RMS of the log ratio between the ordered coalescence times):

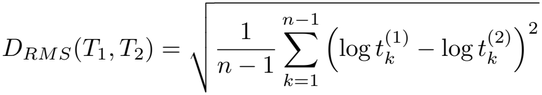

Where 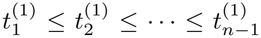 and 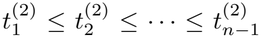 denote the ordered internal coalescence times of *T*_1_ and *T*_2_, respectively, averaged across segregating sites.

We benchmark topological performance using both Kendall-Colijn distance [71] and Robinson-Foulds distance [72]. The Kendall-Colijn metric calculates the distance between two trees by comparing vectors of distances from the Most Recent Common Ancestor (MRCA) of each pair of leaves to the root of the tree. Let *m*(*T*)_*i,j*_ be the number of edges between the root and the MRCA of leaves *i* and *j* in tree *T*. The unweighted KC distance between trees *T*_1_ and *T*_2_ on *n* leaves is the Euclidean distance between their corresponding vectors, which we normalize by the number of leaf pairs 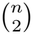 so values remain comparable across sample sizes:

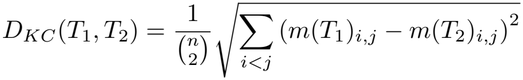

The unweighted, rooted Robinson-Foulds distance measures the topological dissimilarity between two trees based on the symmetric difference of their subtrees. Let *B*(*T*) be the set of all non-trivial subtrees in tree *T*. The normalized rooted RF distance between binary trees *T*_1_ and *T*_2_ on *n* leaves divides the symmetric difference by its maximum possible value 2*n −* 4:

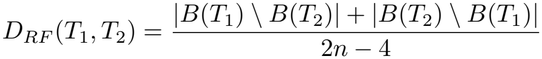

We used *tskit*’s implementations of *D*_*KC*_ and *D*_*RF*_ [61]. To evaluate the similarity of implied site pattern distributions given by inferred trees and the ground truth, we use the symmetric Kullback-Leibler (KL) divergence. Each branch in a tree defines a clade *c* (a specific subset of sampled leaves) and has an associated branch length *l*(*c*). Ignoring recurrent mutation, the probability that a given mutation will be shared by members of a given clade, and only the members of this clade, is equal to the fraction of the tree accounted for by the branch that defines the clade:

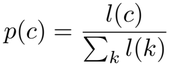

Let *C* = *C*(*T*_1_) *∪ C*(*T*_2_) be the union of all unique clades present in trees *T*_1_ and *T*_2_. Because a clade might be present in one tree but absent in the other—which would result in an undefined logarithm due to a zero probability—we apply additive smoothing. A small constant *ϵ* (e.g., 10^−9^) is added to the probabilities across all clades in *C*, and the values are re-normalized to sum to 1. This yields the smoothed probability distributions *P* and *Q* for trees *T*_1_ and *T*_2_, respectively.

The symmetric KL divergence is then calculated as the average of the two directed KL divergences between these smoothed distributions:

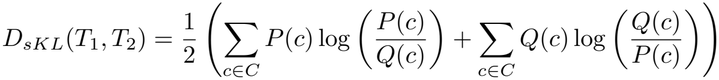

We also sought to quantify the accuracy of methods in terms of positional accuracy of predicted recombination breakpoints and the number of them. For the purposes of these calculations, a breakpoint is defined as a change in topology between adjacent marginal trees, and its location is defined as the number of polymorphisms to the left of the breakpoint in the input alignment. For example, if a breakpoint occurs between the first and second polymorphisms in a genotype matrix, its location is 1. Let *R*(*S*) represent the set of recombination breakpoints for a marginal tree sequence *S*. In cases where a sequence contains no breakpoints, the set defaults to the sequence boundaries {0, *L*}, where *L* is the total number of SNPs in the sequence. To evaluate the structural similarity of recombination breakpoints between two tree sequences, we used the symmetric Chamfer distance, which calculates the average distance from each breakpoint in the first sequence to its nearest neighbor in the second, and vice versa. Given the recombination breakpoint sets *R*_1_ = *R*(*S*_1_) and *R*_2_ = *R*(*S*_2_) for tree sequences *S*_1_ and *S*_2_, respectively, the distance is defined as:

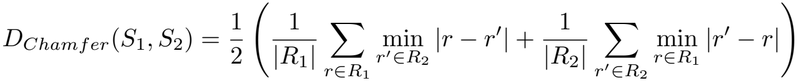

To assess accuracy in the number of inferred recombination breakpoints, we report the signed error in the number of trees (inferred minus true) in the marginal tree sequence.

For each simulated scenario examined in this study, we computed these metrics (RMS log coalescence time error, normalized Kendall-Colijn distance, normalized Robinson-Foulds distance, the Kullback-Leibler divergence for site patterns, breakpoint Chamfer distance, and the mean signed error in the number of trees) across held-out simulated replicates not included in our training or validation set (100 replicates for Neutral and Migration, 98 for Selection, and 54/59 for *D. melanogaster*). The exact same test simulations were used to compute these metrics for *Liana*, Relate, and SINGER.

### 2.7 Analysis of the *D. melanogaster* DPGP3 dataset

We applied our method to 2 Mb windows on the four major chromosome arms of the *D. melanogaster* genome (2L, 2R, 3L, and 3R), extended by 256 flanking SNPs on either side of each window to eliminate boundary artifacts. For each 2 Mb window, we slide a sub-window of 512 SNPs at a stride of 256 and blend overlapping log-TMRCA predictions using raised-cosine (Hann) window weights (yielding a weighted geometric mean in linear space).

Because *Liana* is trained under MSE loss in log-TMRCA space, the trained network approximates the conditional mean E[log *D* | *X*], which by the law of total variance has strictly smaller marginal variance than the true log-TMRCAs 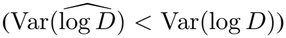. This shrinkage compresses the dynamic range between shallow and deep coalescences and can distort downstream branch-length summaries such as the implied site frequency spectrum (SFS). To correct for this effect without using any empirical data, we perform a post-training variance-matching calibration on held-out simulated replicates drawn from the same prior:

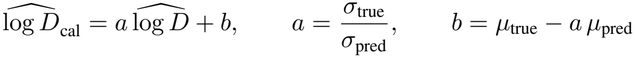

where (*µ*_true_, *σ*_true_) and (*µ*_pred_, *σ*_pred_) are the global mean and standard deviation of true and predicted log *D* across all held-out sites and sample pairs. For the *D. melanogaster* model, fitting on 15 held-out simulated replicates yielded *a* = 1.1736 and *b* = −2.2921 (with diagnostic OLS slope 1.0005, confirming unbiased conditional means prior to variance restoration). Because *a* > 0 is a strictly monotone affine transformation applied uniformly to all pairs at each site, it preserves UPGMA tree topologies identically while restoring the marginal distribution of log-TMRCAs and branch lengths.

After applying our calibrated model and obtaining an inferred marginal tree sequence, we sampled 5000 trees from each of the four DPGP3 chromosomes and estimated the diploid effective population size as a function of time ago in generations using the coalescent intervals observed and a piecewise-constant demographic model as follows. First, trees are sampled with probability proportional to the physical length of the genomic window they were inferred to correspond to. Time is then divided into 35 log-spaced bins spanning from 5 percent before the most recent coalescent event to 5 percent after the oldest event. For each bin *i*, we aggregate the total coalescent opportunity *O*_*i*_ across all trees, where a tree with *k* surviving lineages over time *dt* adds 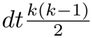 to the opportunity. We then count the total coalescent events *C*_*i*_ within that bin. Finally, we calculate the diploid effective population size using the maximum likelihood formula 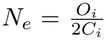 so that estimates are directly comparable to diploid estimates from SMC++ [1]. Because different trees in the sequence may have shared coalescences, and we treat them as independent events in this calculation, our likelihood can be thought of as a composite likelihood across trees in the marginal tree sequence. We also estimated the expected folded SFS given our tree sequences and compared this to the observed folded SFS computed across all four chromosomes.

## 3 RESULTS

### 3.1 Overview of *Liana*’s inference framework

*Liana* takes an alignment of genotypes at SNPs or other biallelic polymorphisms, along with the distances between adjacent polymorphisms, and wavelet coefficients computed on each haploid across the chromosome and outputs an estimate of the local pairwise-TMRCA at each segregating site in the alignment. The model’s weights are learned by training on data simulated under a specified prior; for the priors used in this study, the training simulation replicates correspond to regions *≥* 2 Mb in length. After obtaining the coalescent time estimates for each pair of haplotypes, 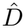, at each site, we perform UPGMA hierarchical clustering to obtain a binary tree topology and internal node time estimates. To form the final marginal tree sequence, we then move from left to right along the chromosome and collapse adjacent sites with identical topologies into recombinant blocks. During this merging process, in cases where two regions that share the same topology were interrupted by a very short stretch of sequence (1 or 2 SNPs) for which a different topology was predicted, the short intervening region is assigned the topology of the surrounding trees. Finally, within each resulting block we smoothed the coalescent times across sites for each block by taking the geometric mean. We note that nothing about the algorithm specified thus far enforces proper SPR transitions from tree to tree at recombination breakpoints as would be found given the underlying ARG nor prevents topologies that would be inconsistent with the genotypes of polymorphisms in the region under the infinite sites assumption. While this is a disadvantage compared to other approaches, we show below that *Liana*’s accuracy is highly competitive with these methods nonetheless.

The workflow for training *Liana* and applying it to genomic data proceeds as follows:

1. Define a prior based on the species of interest by setting distributions for the mutation and recombination rates, a range of possible past demographic changes, and the observed number of sites in a given genomic window. Potentially specify distributions for other dynamics such as background selection or selective sweeps if desired.
2. Simulate a set of training replicates using an appropriate population genetic simulator. We currently support *msprime* [73], *discoal* [64], and SLiM [74], but other simulators could also be used within this framework.
3. Train via gradient descent, optionally starting with our provided pre-trained weights and fine-tuning, and optionally fit post-training variance-matching calibration on held-out simulated replicates (liana_calibrate).
4. Compare inference accuracy to Relate, SINGER, or other existing ARG inference methods on a simulated test set. An example workflow for this is included in *Liana*’s GitHub repository.
5. If the benchmark results reveal good performance relative to the chosen standard(s), apply to the dataset of interest. Potentially limit analysis to regions of the chromosome assumed to be included in the defined prior (e.g. omit regions with little or no recombination).
6. Assess fit (e.g. in terms of the observed SFS and that expected under the inferred genealogies) before proceeding with analysis on the obtained marginal tree sequence.

### *3.2 Liana* infers more accurate genealogies than previous methods

We benchmarked *Liana* against Relate and SINGER across four demographic and evolutionary scenarios (Table 1): a single-population model evaluated at sample sizes *n* ∈ {2, 4, 8, 16, 24} diploids, a two-population uni-directional migration scenario (*n* = 16 diploids), a *D. melanogaster* prior (*n* = 32 haploids), and a positive selection scenario (*n* = 16 diploids; Table 5). For each of these scenarios, a trajectory of continuous population size change was drawn from the Chebyshev polynomial prior described in the Methods. We then evaluated genealogical inference accuracy for each scenario on a set of test simulations by comparing the true and inferred tree topologies, TMRCAs for each pair of haploid genomes, numbers and locations of recombination breakpoints, and expected numbers of mutations shared by each subset of samples (referred to as “site-pattern divergence”). As described below, across most metrics and scenarios, *Liana* substantially outperforms Relate and matches or improves upon SINGER (Figure 6).

**Figure 6:**
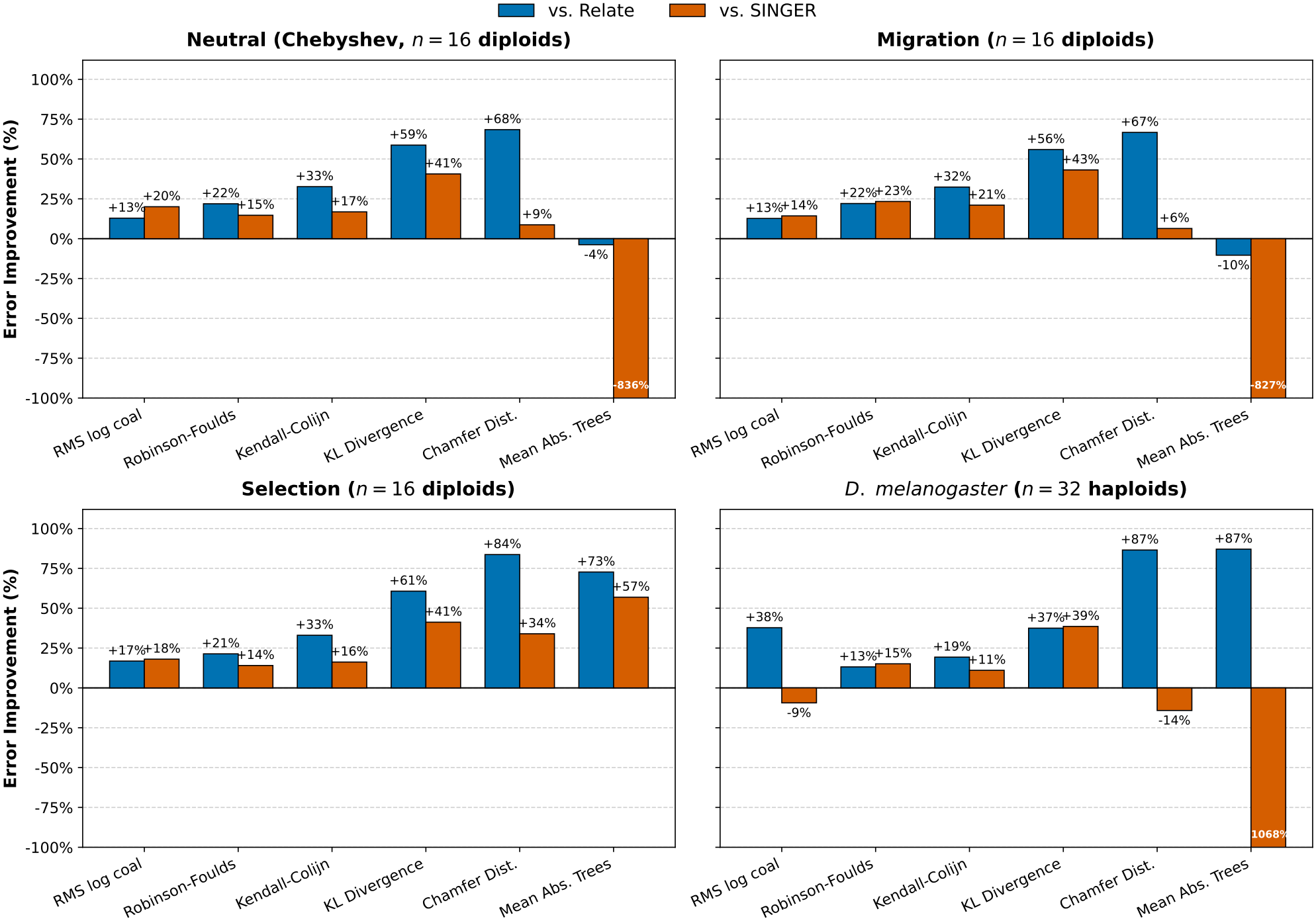
Comparison of error reduction achieved by *Liana* relative to Relate and SINGER across all four priors tested (Neutral, Migration, and Selection at *n* = 16 diploids; *D. melanogaster* at *n* = 32 haploids; tree-count bars reflect absolute tree-count error). Positive values indicate better performance.

In the single-population scenario, *Liana* consistently achieves the lowest topological error, coalescence time error (*D*_*RMS*_), and site-pattern divergence across all sample sizes *n* ∈ {2, 4, 8, 16, 24} (Supplementary Figure 1, Supplementary Figure 2, and Table 2), including upward generalization to *n* = 24 diploids. For recombination breakpoints, *Liana* substantially outperforms Relate in Chamfer distance across all sample sizes, matches SINGER at *n* = 16, and improves upon SINGER at *n* = 24, while SINGER generally infers fewer excess trees than *Liana* except at *n* = 8.

**Table 2:**
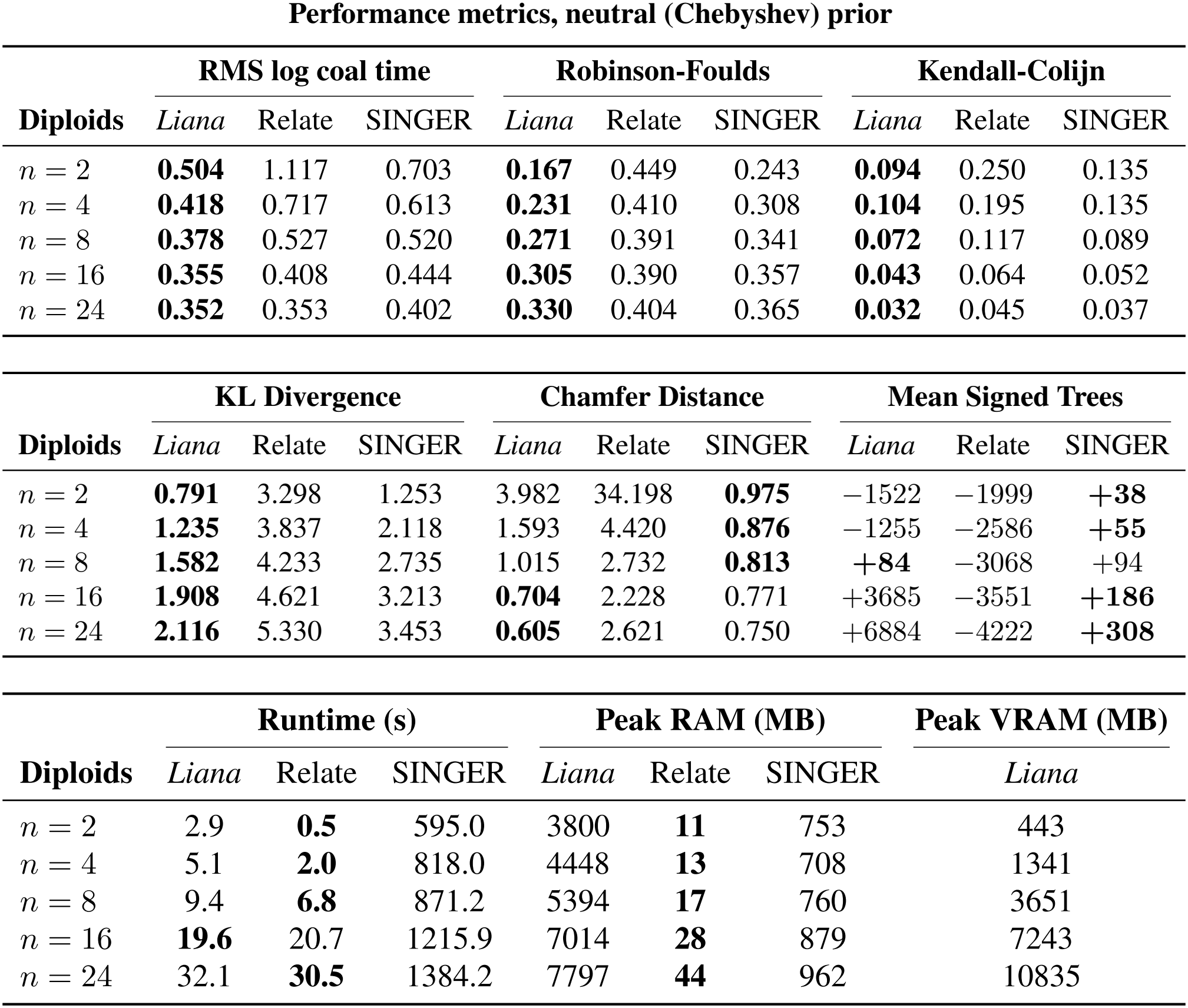
Average performance metrics and computational resources by method and sample size, computed over 100 2.5 Mb replicates drawn from our neutral Chebyshev prior. Mean Signed Trees reports inferred minus true tree count (closest to 0 highlighted in bold). Best performance per sample size is highlighted in bold; Relate and SINGER run on CPU (no VRAM).

Similar patterns hold in the two-population migration scenario (Supplementary Figure 3 and Table 3), where *Liana* outperforms both competitors in coalescence time accuracy, tree topology, and site-pattern KL divergence, matches SINGER on breakpoint Chamfer distance, and trails SINGER only in tree-count error (*n* = 16 for all comparisons). Under the *D. melanogaster* prior (Table 4), *Liana* again achieves the lowest topological and site-pattern errors and is roughly 2× faster than Relate and over 260× faster than SINGER, while SINGER attains lower coalescence-time, Chamfer, and tree-count errors.

**Table 3:**
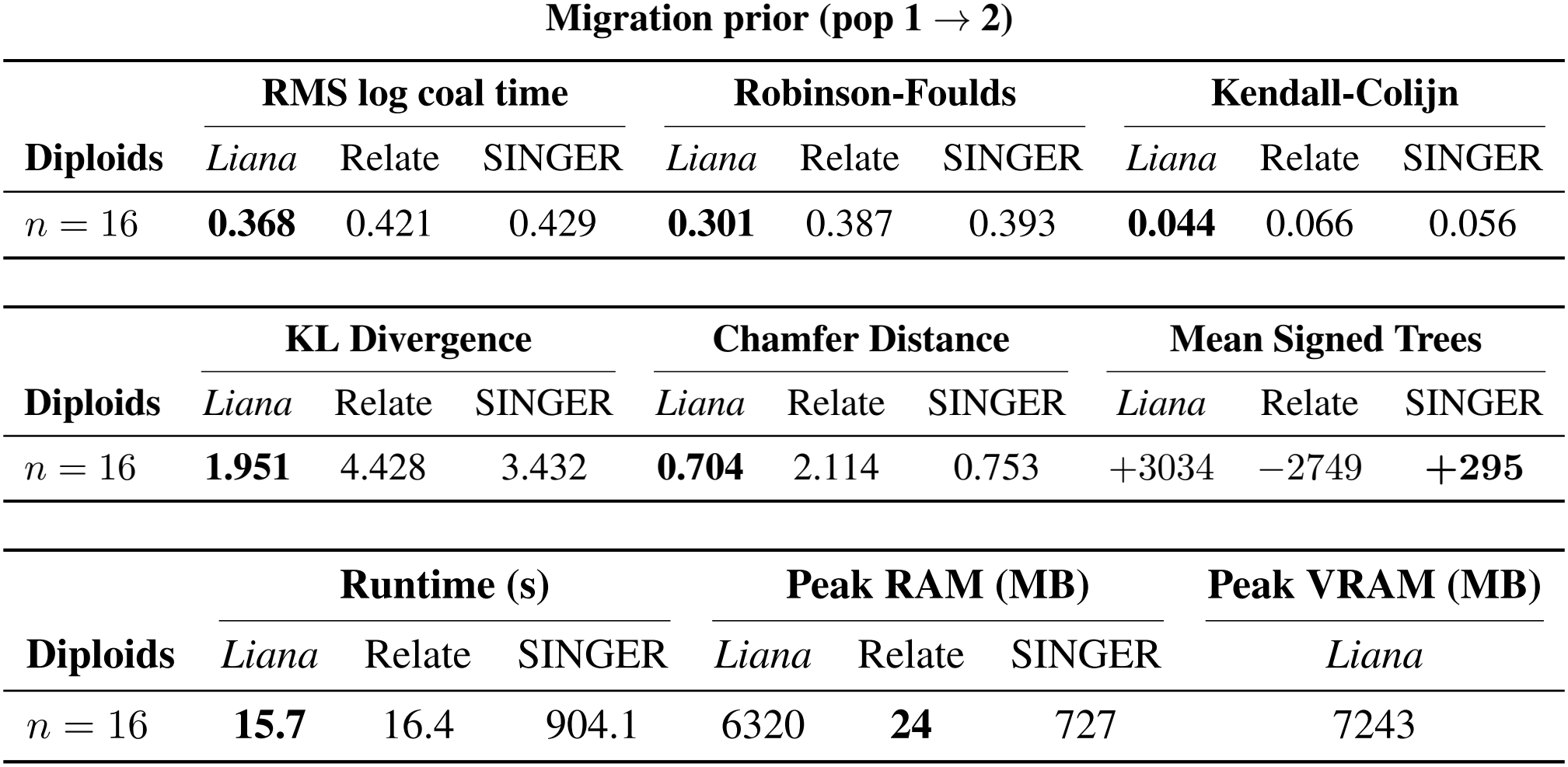
Average performance metrics and computational resources by method for *n* = 16 diploids for the two-population migration scenario (8 diploids from each population), computed over 100 2.5 Mb replicates. Mean Signed Trees reports inferred minus true tree count (closest to 0 highlighted in bold). Best performance is highlighted in bold.

|  | **RMS log coal time** |  |  | **Robinson-Foulds** |  |  | **Kendall-Colijn** |  |  |
| **Diploids** | *Liana* | Relate | SINGER | *Liana* | Relate | SINGER | *Liana* | Relate | SINGER |
|---|---|---|---|---|---|---|---|---|---|
| *n* = 16 | **0.368** | 0.421 | 0.429 | **0.301** | 0.387 | 0.393 | **0.044** | 0.066 | 0.056 |
|  | **KL Divergence** |  |  | **Chamfer Distance** |  |  | **Mean Signed Trees** |  |  |
| **Diploids** | *Liana* | Relate | SINGER | *Liana* | Relate | SINGER | *Liana* | Relate | SINGER |
| *n* = 16 | **1.951** | 4.428 | 3.432 | **0.704** | 2.114 | 0.753 | +3034 | −2749 | **+295** |
|  | **Runtime (s)** |  |  | **Peak RAM (MB)** |  |  | **Peak VRAM (MB)** |  |  |
| **Diploids** | *Liana* | Relate | SINGER | *Liana* | Relate | SINGER | *Liana* |  |  |
| *n* = 16 | **15.7** | 16.4 | 904.1 | 6320 | **24** | 727 | 7243 |  |  |

**Table 4:** Average performance metrics (normalized Robinson-Foulds and Kendall-Colijn) and computational resources by method for *n* = 32 haploids for the *D. melanogaster* prior, computed over 54 2 Mb replicates for *Liana* and Relate and 59 replicates for SINGER. Mean Signed Trees reports inferred minus true tree count (closest to 0 highlighted in bold). Best performance is highlighted in bold.

|  | **RMS log coal time** |  |  | **Robinson-Foulds** |  |  | **Kendall-Colijn** |  |  |
| **Haploids** | *Liana* | Relate | SINGER | *Liana* | Relate | SINGER | *Liana* | Relate | SINGER |
|---|---|---|---|---|---|---|---|---|---|
| *n* = 32 | 0.559 | 0.898 | **0.511** | **0.539** | 0.621 | 0.635 | **0.069** | 0.086 | 0.078 |
|  | **KL Divergence** |  |  | **Chamfer Distance** |  |  | **Mean Signed Trees** |  |  |
| **Haploids** | *Liana* | Relate | SINGER | *Liana* | Relate | SINGER | *Liana* | Relate | SINGER |
| *n* = 32 | **4.776** | 7.640 | 7.777 | 0.113 | 0.836 | **0.099** | +3005 | −25054 | **+168** |
|  | **Runtime (s)** |  |  | **Peak RAM (MB)** |  |  | **Peak VRAM (MB)** |  |  |
| **Haploids** | *Liana* | Relate | SINGER | *Liana* | Relate | SINGER | *Liana* |  |  |
| *n* = 32 | **69.9** | 136.1 | 18591.1 | 22260 | **116** | 4561 | 7243 |  |  |

**Table 5:** Average performance metrics and computational resources by method for *n* = 16 diploids for the selection scenario, computed over 98 replicates. Mean Signed Trees reports inferred minus true tree count (closest to 0 highlighted in bold). Best performance is highlighted in bold.

|  | **RMS log coal time** |  |  | **Robinson-Foulds** |  |  | **Kendall-Colijn** |  |  |
| **Diploids** | *Liana* | Relate | SINGER | *Liana* | Relate | SINGER | *Liana* | Relate | SINGER |
|---|---|---|---|---|---|---|---|---|---|
| *n* = 16 | **0.350** | 0.421 | 0.427 | **0.316** | 0.402 | 0.368 | **0.044** | 0.065 | 0.052 |
|  | **KL Divergence** |  |  | **Chamfer Distance** |  |  | **Mean Signed Trees** |  |  |
| **Diploids** | *Liana* | Relate | SINGER | *Liana* | Relate | SINGER | *Liana* | Relate | SINGER |
| *n* = 16 | **1.861** | 4.735 | 3.166 | **0.384** | 2.351 | 0.582 | **−2653** | −9773 | −6190 |
|  | **Runtime (s)** |  |  | **Peak RAM (MB)** |  |  | **Peak VRAM (MB)** |  |  |
| **Diploids** | *Liana* | Relate | SINGER | *Liana* | Relate | SINGER | *Liana* |  |  |
| *n* = 16 | 20.4 | **19.3** | 885.5 | 15475 | **28** | 869 | 7243 |  |  |

### 3.3 *Liana* estimates reasonable coalescence times in *D. melanogaster*

To evaluate *Liana* on empirical data with missing genotypes, we applied the trained and simulation-calibrated *D. melanogaster* model to 2 Mb windows sliding across chromosome arms 2L, 2R, 3L, and 3R for a subset of 32 haploid genomes sampled from Siavonga, Zambia for the DPGP3 project [65]. We compared the expected folded site frequency spectrum (SFS) implied by the inferred tree sequences (sampling 5000 trees per chromosome) to the observed SFS from these genomes, finding close agreement (Figure 7). We then estimated a population-size trajectory from these trees (Methods), obtaining comparable results to those from Terhorst et al. [1]. Thus, the marginal tree sequences produced by running *Liana* on real population genomic data appear to be sound.

**Figure 7:**
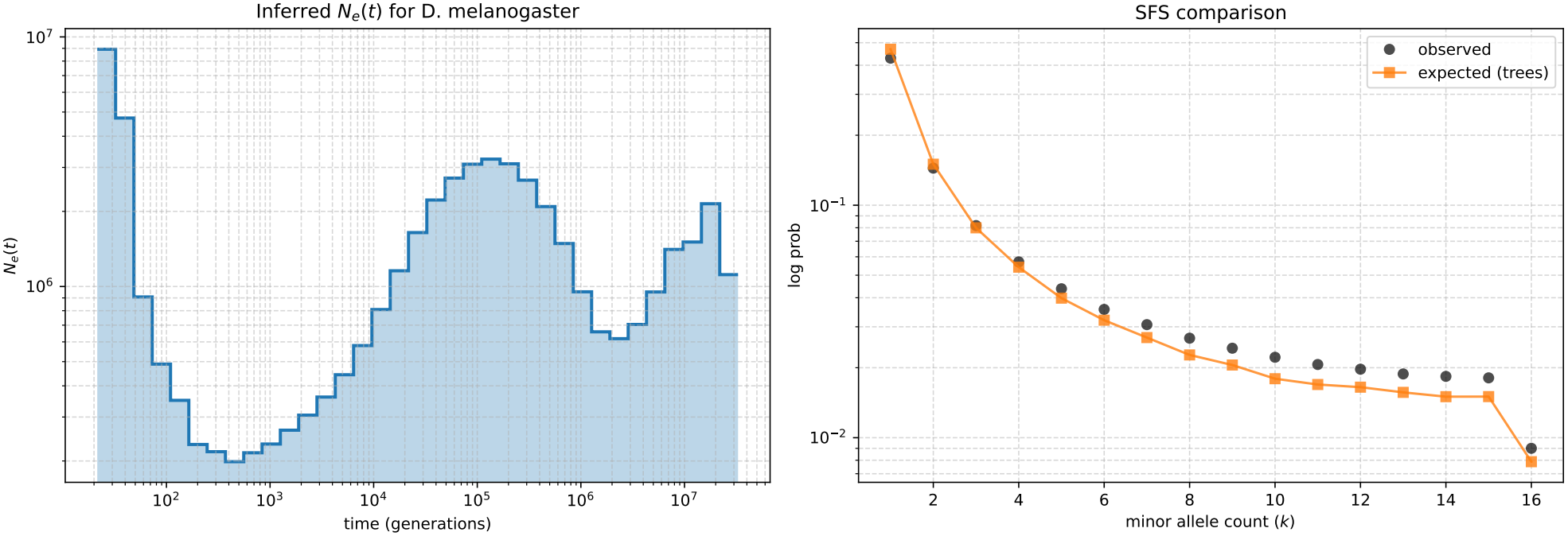
**Left:** An estimation of effective population size as a function of time in generations obtained from using our method on 32 haploids across four chromosomes from DPGP3. **Right:** A comparison of the empirical folded SFS observed across the chromosomes and an estimate of the expected SFS given our inferred tree sequences. Each panel was computed using a sample of 5000 inferred trees from each chromosome. The observed SFS was computed using all sites from all four chromosomes analyzed.

### 3.4 Computational cost

We benchmarked wall-clock runtime and peak memory usage for *Liana*, Relate, and SINGER across all simulated test scenarios (Table 2, Table 3, Table 4, and Table 5). During inference on 2.5 Mb human-like neutral replicates, *Liana*’s runtime scales from 2.9 s at *n* = 2 diploids (4 haplotypes) to 19.6 s at *n* = 16 (32 haplotypes) and 32.1 s at *n* = 24 (48 haplotypes). This is comparable to Relate (0.5 s at *n* = 2, 20.7 s at *n* = 16, and 30.5 s at *n* = 24, including five iterations of `RelateCoalescentRate` population-size estimation) and 43×–205× faster than SINGER (595.0 s at *n* = 2, 1,215.9 s at *n* = 16, and 1,384.2 s at *n* = 24 for 100 thinned MCMC samples). Similar results hold under migration (15.7 s for *Liana* vs. 16.4 s for Relate and 904.1 s for SINGER at *n* = 16) and positive selection (20.4 s vs. 19.3 s and 885.5 s), while under the higher-diversity *D. melanogaster* prior (32 haploids, 2 Mb) *Liana* is nearly 2× faster than Relate and 266× faster than SINGER (69.9 s vs. 136.1 s and 18,591.1 s).

In terms of memory, CPU-only Relate is the lightest (24–28 MB peak RAM across human-like scenarios with *n* = 16 and 116 MB in *D. melanogaster*), followed by SINGER (727–879 MB in human-like scenarios and 4.6 GB in *D. melanogaster*), whereas *Liana* requires 7.2 GB of GPU VRAM and 6.3–15.5 GB of host RAM in human-like scenarios (22.3 GB in *D. melanogaster*), with the host RAM usage reflecting the cost of loading PyTorch and storing wavelet coefficients and pairwise distance matrices. On empirical whole-chromosome data (32 *D. melanogaster* haploids from DPGP3, spanning 21.1–27.9 Mb and 0.84–1.11 million polymorphic sites per arm), streaming neural inference on a single consumer NVIDIA RTX 3060 (12 GB VRAM) took 13–17 minutes per chromosome arm (~59 minutes total across 2L, 2R, 3L, and 3R). Once the distance matrices were estimated, multi-threaded tree-sequence reconstruction implemented in Rust (`tsq_builder`) was completed for all four arms in ~3.3 minutes total.

Training is more memory- and compute-intensive than inference: for example, training the *D. melanogaster* model (window size 512 SNPs, variable sample sizes of 4–32 haplotypes, 200 epochs) on a single 40 GB GPU node took 30.3 hours (~9.1 minutes per epoch). In general, while training can require substantial GPU memory (approximately 24–40 GB VRAM for 32 haplotypes, reducible via bfloat16 mixed precision and gradient checkpointing), inference can be accomplished on a single consumer GPU with 8–12 GB VRAM.

## 4 DISCUSSION

Deep learning methods have been applied to many different areas of evolutionary inference (reviewed in [75]–[79]). This includes tools for various problems in population genetics, but it is perhaps recent advances in this vein in the field of phylogenetics that are most relevant for the task of inferring ARGs or marginal tree sequences. The first deep learning methods for inferring trees adopted a classification approach, with the predicted class corresponding to the inferred tree topology [40], [41]. While these methods were fast and accurate, because the number of topologies explodes as the sample size increases, this approach is only viable for a handful of input sequences. By instead using a generative adversarial network to select tree topologies from which simulated alignments resemble the observed data, Smith and Hahn [80] were able to infer trees for larger samples (up to 15 sequences). More recently, neural networks have been designed to estimate the evolutionary distances between sequences and to use this information to add new sequences to existing backbone trees [42], [43], in principle allowing the construction of large phylogenies. The most relevant of these to the present study is LucaPhylo [43], which embeds sequences in a hyperbolic latent space that accommodates the wide range of distances found in phylogenetic trees. While this method can accurately infer the relationships between highly divergent RNA virus sequences, it cannot use whole genome data and can only add taxa to a single tree rather than handling recombination.

Population genetics as a field has become more focused on inferring genome-wide genealogies and using them for downstream tasks; although this approach is unusual in that it requires a highly challenging inference step to first be performed to generate (probably highly inaccurate) input for the desired task [19], it has shown promise for several problems even when using inferred rather than true ARGs [19]–[24]. It is therefore important to ask whether advances analogous to those obtained by applying neural networks to phylogenetic inference can also be accrued when inferring ARGs or marginal tree sequences from genome samples of a recombining population. To this end, we constructed *Liana*, the first end-to-end neural network for estimating evolutionary relationships from population genetic data. Its performance is encouraging: across all the scenarios we benchmark, *Liana* outperforms its competition according to most metrics, making the most significant gains in estimating coalescence times and tree topologies for small samples of haplotypes. *Liana* is also uniquely flexible, as unlike existing methods it can be given complex priors incorporating migration, selection, or missing data— the user only needs to include these or whichever other phenomena they desire in their simulated training data. We have strived to make *Liana* accessible both for application to new datasets and for benchmarking, and the workflow we describe in the Results for training, testing, and running *Liana* is included in detail in the code repository.

*Liana* in its current form does have several notable limitations. First, the maximum sample size that we have succeeded in running *Liana* on to date is 48 haplotypes (*n* = 24 diploids at inference, generalizing upward from 32 haplotypes during training). The reason for our relatively modest sample sizes is that the input for the entire sample must be able to fit in available GPU memory. While using more and/or larger GPUs or memory-saving strategies like activation checkpointing and mixed precision could somewhat mitigate this, a more desirable strategy would be one that allows the tool to use larger samples while remaining accessible to researchers without access to massive GPU computing resources. One possible remedy would be to run *Liana* on overlapping subsets of a larger sample and combine the results across subsets: because *Liana*’s output pairwise TMRCAs 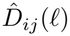 are already calibrated in generations via the per-site scale head *s*(*ℓ*), overlapping “anchor” haplotypes shared across subsets could be used either to merge subset distance matrices directly or to align subset Lorentz embeddings via hyperbolic isometries (rotations/boosts) prior to tree reconstruction. Another limitation is that, while *Liana* shares information across sites when generating embeddings, it does not share information when building trees from these embeddings. As a result, there is no explicit prediction about which internal nodes are shared by which trees, information that is inferred by some other methods (e.g. [8], [11], [12]). Efforts to directly build an ARG from a sequence of distance matrices obtained from these embeddings could rectify this. Finally, while SINGER’s estimates of the number of trees in the marginal tree sequence are quite accurate, and Relate tends to substantially underestimate the number of trees, *Liana* overestimates them at larger sample sizes (*n* = 16, 24). This overestimation may be a result of independent site-by-site UPGMA clustering producing different outcomes at low-confidence splits for adjacent trees. Future work could mitigate this either during training—by adding a spatial smoothness or total-variation penalty on adjacent pairwise distance matrices along the chromosome—or during decoding, by replacing independent per-site UPGMA with a penalized-changepoint or dynamic-programming decoder (e.g., Viterbi-style smoothing across candidate topologies) that only introduces a new marginal tree when the distance improvement exceeds a recombination penalty.

In spite of these limitations, *Liana* still delivers impressive performance. It is highly accurate according to estimated tree topologies, coalescence times, and recombination breakpoint locations. Once trained, *Liana* is very fast, making predictions across the entire autosomal genome for a sample of 32 *D. melanogaster* haploid specimens in roughly an hour on a single consumer NVIDIA RTX 3060 GPU with 12 GB VRAM. The training process, while more computationally intensive, is also reasonably fast and can be performed on a machine with a single GPU. For example, training the *D. melanogaster* model took ~ 30 hours on a single 40 GB GPU compute node. Thus, although more advances are required to fully match the capabilities of existing methods, *Liana* represents an important first step toward fast, accurate, and scalable genealogical inferences for recombining populations via neural networks.

### 4.1 Data and software availability

The software is publicly available and open source at https://github.com/SchriderLab/liana, where we include tools and documentation for every step of this workflow including prior definition and benchmarking against Relate and SINGER. At present, the software requires use of a GPU for both training and inference. We also provide pre-trained models and their corresponding datasets (training, validation, and evaluation) for all of the scenarios specified in Table 1 so that the results can be independently replicated.

## ACKNOWLEDGMENTS

This work was funded by the National Institutes of Health under award number R35GM138286.

## Appendix A Graph convolutional neural networks

Graph convolutional neural networks (GCNs) [81] were proposed as a generalization to convolutional neural networks (CNNs) and take as input graphs or a set of nodes and a set of edges representing connections between them. Since their initial proposal, GCNs, like CNNs, have found applications across various fields and problems including network analysis, chemistry, 3D mesh analysis and classification, and many others [82]–[85].

Graph convolution works analogously to image convolution in that messages or signals from adjacent locations in the input are combined (via an operation such as a weighted sum), but in graph convolution adjacency is defined by a set of edges (which are pairs of indices) that point to elements in an ordered set which are usually referred to as the nodes of a graph. Like pixels have features, usually in the form of RGB values, nodes are given a vector of input features and together with the edges make up the inputs to a graph convolution operator. Note that image convolution can be thought of as a special case of graph convolution, where the nodes are the pixels, and the graph is a lattice that connects adjacent nodes. We first describe vanilla graph convolution [81], which was the first GCN form proposed and that which all other forms of graph convolution build upon. The vanilla GCN operation can be written as a series of matrix multiplications:

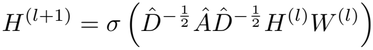

where Â = *A* + *I* is the adjacency matrix with added self-loops (*I* being the identity matrix) and binary entries *a*_*ij*_ = 1 if and only if (*i, j*) ∈ *E*. 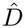 is the corresponding diagonal degree matrix where 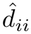 is the degree of node *i* including its self-loop. *H*^(*l*)^ represents the node feature matrix at layer *l* (with *H*^(0)^ serving as the initial input features *X*), *W* ^(*l*)^ is the trainable weight matrix for that specific layer, and *σ*(*·*) denotes a non-linear activation function such as ReLU. One can also write the convolution in terms of the updated node feature, which can be seen as the normalized sum of “messages” (transformed node features) from nodes in its neighborhood (nodes it shares an edge with):

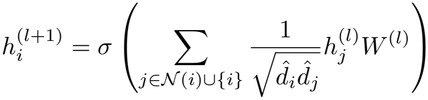

where 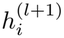 is the updated feature vector for node *i* at the next layer *l* + 1 and *N* (*i*) is the set of neighboring nodes connected to node *i*. The term *N* (*i*) *∪{i*} explicitly includes node *i*’s own features from the previous layer (the self-loop).

### A.1 Graph Attention Networks and GATv2Conv

Building upon standard graph convolutions, Graph Attention Networks (GATs) [86] introduce a self-attention mechanism to message passing. Unlike vanilla GCNs that rely on static, topology-based normalizations (such as node degrees) to scale neighbor messages, GATs allow each node to dynamically compute the importance of incoming messages from its neighborhood. The original GAT architecture achieved this by projecting the concatenated features of a query node and a key (neighbor) node into a scalar attention score, which was then passed through a LeakyReLU activation and normalized via a softmax function. However, the original GAT formulation suffered from a structural limitation known as “static attention.” Because the learnable attention projection vector was applied linearly before the non-linearity, the ranking of attention scores across neighbors was unconditioned on the specific target query node. To resolve this limitation, GATv2 [56] modifies the order of internal operations to introduce a strictly more expressive, dynamic attention mechanism. In GATv2, the non-linear activation is applied before the attention vector projects the concatenated features. The unnormalized attention score *e*_*ij*_ between a target node *i* and neighbor *j* is computed as:

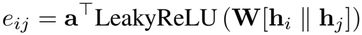

where **h**_*i*_ and **h**_*j*_ are the feature vectors of the target and source nodes, **W** is a trainable weight matrix, *∥* denotes vector concatenation, and **a** is a trainable attention projection vector. These scores are then normalized across the neighborhood *N* (*i*) using the softmax function:

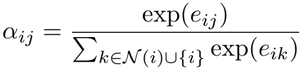

The updated node feature 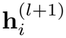 is calculated as the attention-weighted sum of the linearly transformed neighbor features:

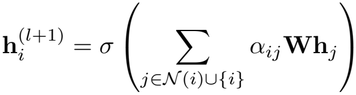

## Appendix B Exact tree embeddings in ℝ^1,*n*−1^

In this section, we prove that the leaves of any rooted, weighted ultrametric binary tree with *n* leaves admit an exact, zero-distortion isometric embedding into Minkowski space ℝ^1,*n*−1^—justifying our use of hyperbolic Lorentz embeddings in *Liana*. To establish this result, our goal is to show that the hyperbolic Gram matrix *G*_*ij*_ = − cosh(*D*_*ij*_) has the exact *O*(1, *n* − 1) Minkowski eigensignature: one negative eigenvalue (corresponding to the single time-like coordinate) and *n* − 1 strictly positive eigenvalues (corresponding to the *n* − 1 space-like coordinates). We prove this by working with *M* = −*G* = cosh(*D*), using induction over the tree hierarchy together with Weyl’s eigenvalue interlacing theorem and a trace bound to show that *M* has exactly one positive eigenvalue and *n* − 1 negative eigenvalues.

**Proposition 1**. *Let T be a weighted rooted binary tree with n leaves, where the path distance between any two leaves i and j through their most recent common ancestor is defined as D*_*ij*_ = 2*t*_*MRCA*_(*i, j*). *There exists an exact isometric embedding of the leaves of T into the* (*n*−1)*-dimensional Minkowski space* ℝ^1,*n*−1^ *such that the Lorentz distance between any two leaves satisfies d*_*ℒ*_(*x*_*i*_, *x*_*j*_) = *D*_*ij*_.

*Proof*. To map the discrete tree metric *D* into the Lorentz model of Minkowski space, we construct the hyperbolic Gram matrix *G* ∈ ℝ^*n×n*^ where *G*_*ij*_ = − cosh(*D*_*ij*_). By classical hyperbolic distance geometry theorems [87], [88], this embedding is mathematically exact if and only if *G* has exactly one negative eigenvalue and *n* − 1 non-negative eigenvalues.

Let *M* = −*G* = cosh(*D*). Multiplying a matrix by −1 flips the signs of its eigenspectrum, and thus we seek to show *M* has exactly one positive eigenvalue. Because the coalescent tree *T* is hierarchical, its leaves can be partitioned into a left subtree and a right subtree that merge at the root. Therefore, *M* can be written as a symmetric block matrix:

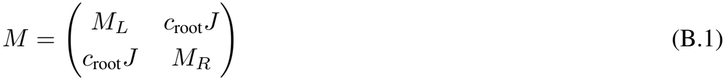

where *M*_*L*_ and *M*_*R*_ are the cosh(*D*) matrices for the left and right subtrees, *J* is a matrix of all ones, and *c*_root_ = cosh(2*t*_root_). Because the root represents the maximum time depth, *c*_root_ is strictly greater than any element within *M*_*L*_ or *M*_*R*_.

**Lemma 1**. *For any subtree matrix M*_*k*_ *and any constant c* > max(*M*_*k*_), *the shifted matrix M*_*k*_ − *cJ is strictly negative definite*.

*Proof of Lemma*. We proceed by induction on the number of leaves. For the base case of a single leaf (*n* = 1), *M*_*k*_ = [1]. For any *c* > 1, 1 − *c* < 0, making the 1 × 1 matrix strictly negative definite.

Assume the hypothesis holds for the left and right subtrees, with corresponding cosh(*D*) matrices *M*_*L*_ and *M*_*R*_. Consider the parent subtree *T*_*k*_ formed by joining these two subtrees at an internal node of height *t*_*k*_, so that every pair of leaves split across the left and right subtrees shares path distance 2*t*_*k*_ and therefore has off-diagonal entry *c*_*k*_ = cosh(2*t*_*k*_) in the parent matrix *M*_*k*_. Subtracting any constant *c > c*_*k*_ from every entry of *M*_*k*_ yields:

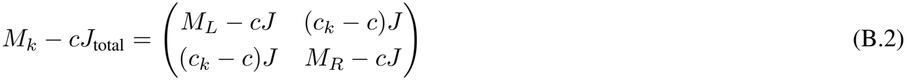

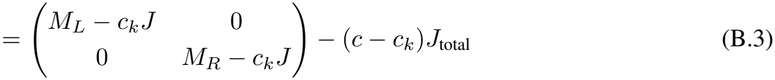

Here, *J*_total_ = **11**^*⊤*^ denotes the all-ones matrix of the full size of *M*_*k*_ (matching the total number of leaves in the parent subtree *T*_*k*_), whereas each *J* inside the blocks denotes an all-ones matrix sized to match its respective sub-block (*M*_*L*_, *M*_*R*_, or the cross-subtree off-diagonal blocks). Let *B* be the block-diagonal matrix in the above equation. By our inductive assumption, because *c*_*k*_ > max(*M*_*L*_) and *c*_*k*_ > max(*M*_*R*_), both blocks are strictly negative definite, making *B* strictly negative definite. The second term is a rank-1 matrix scaled by −(*c − c*_*k*_). Because *c > c*_*k*_, subtracting this positive semi-definite matrix from the negative definite matrix *B* yields a strictly negative definite matrix. The lemma holds.

Returning to the full unshifted matrix *M* at the root, we apply the exact same block factorization:

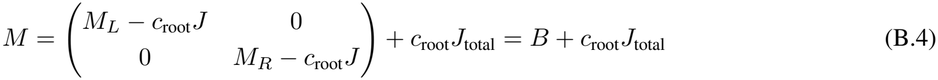

By the lemma, *B* is strictly negative definite. The matrix *c*_root_*J*_total_ is a rank-1 positive semi-definite matrix. According to Weyl’s eigenvalue interlacing theorem [89], adding a rank-1 positive matrix to a negative definite matrix can shift at most one eigenvalue into the positive domain. All other eigenvalues must remain negative. Thus, *M* has at most one positive eigenvalue.

Finally, we evaluate the trace of *M*. The diagonal elements of *M* represent the distance from a leaf to itself: *M*_*ii*_ = cosh(0) = 1 and thus Tr(*M*) = *n*. Since *n* ≥ 1 and the trace is strictly positive, the sum of the eigenvalues is positive, requiring *M* to have at least one positive eigenvalue.

Therefore, *M* has exactly one positive eigenvalue and *n* − 1 negative eigenvalues. Consequently, the hyperbolic Gram matrix *G* = −*M* has exactly one negative eigenvalue and *n* − 1 positive eigenvalues. This eigensignature perfectly matches the *O*(1, *n* − 1) geometry of Minkowski space, guaranteeing an exact, zero-distortion isometric embedding.

## Supplementary Figures

**Supplementary Figure 1:**
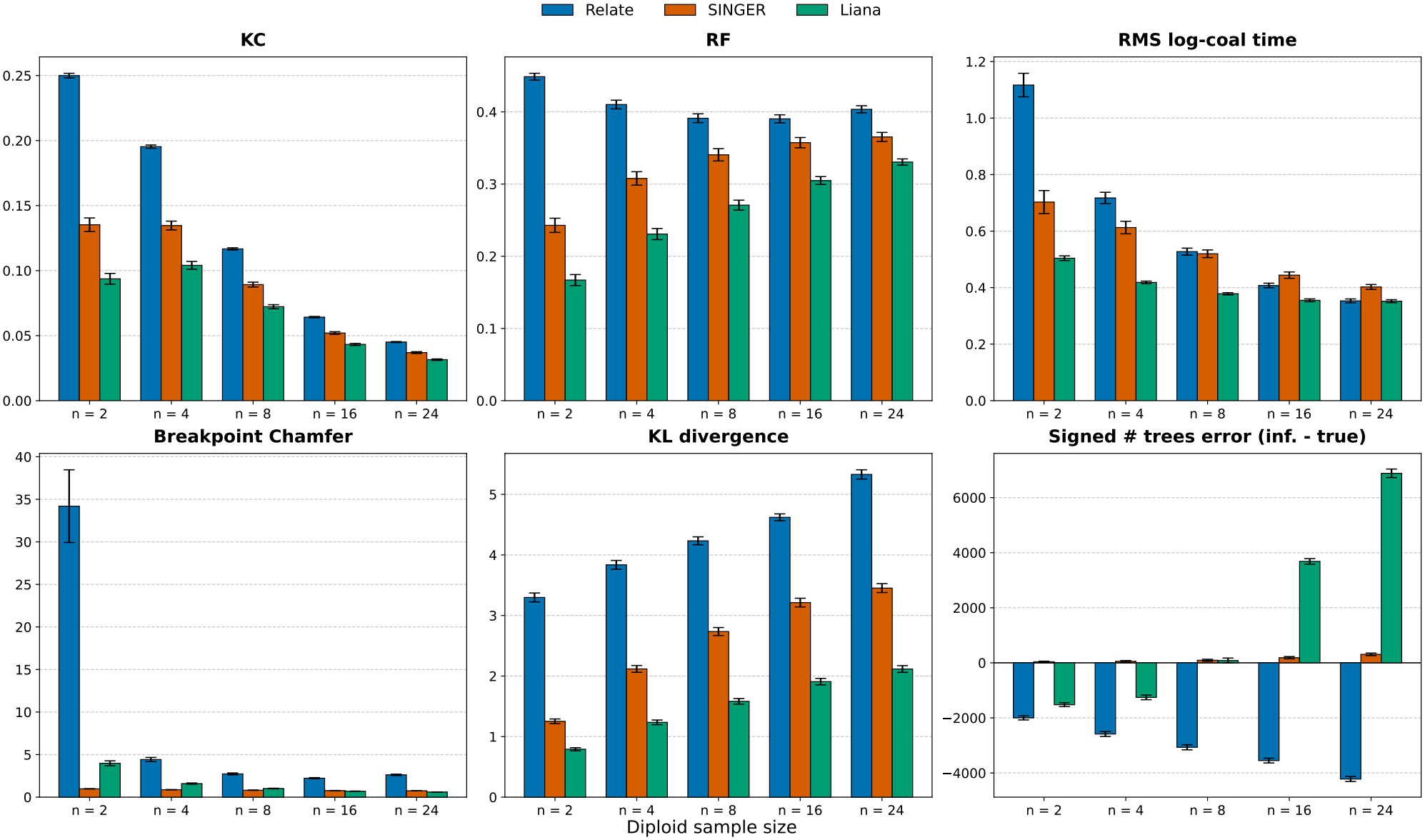
Comparison between our method and Relate and SINGER over 100 2.5 Mb replicates.

**Supplementary Figure 2:**
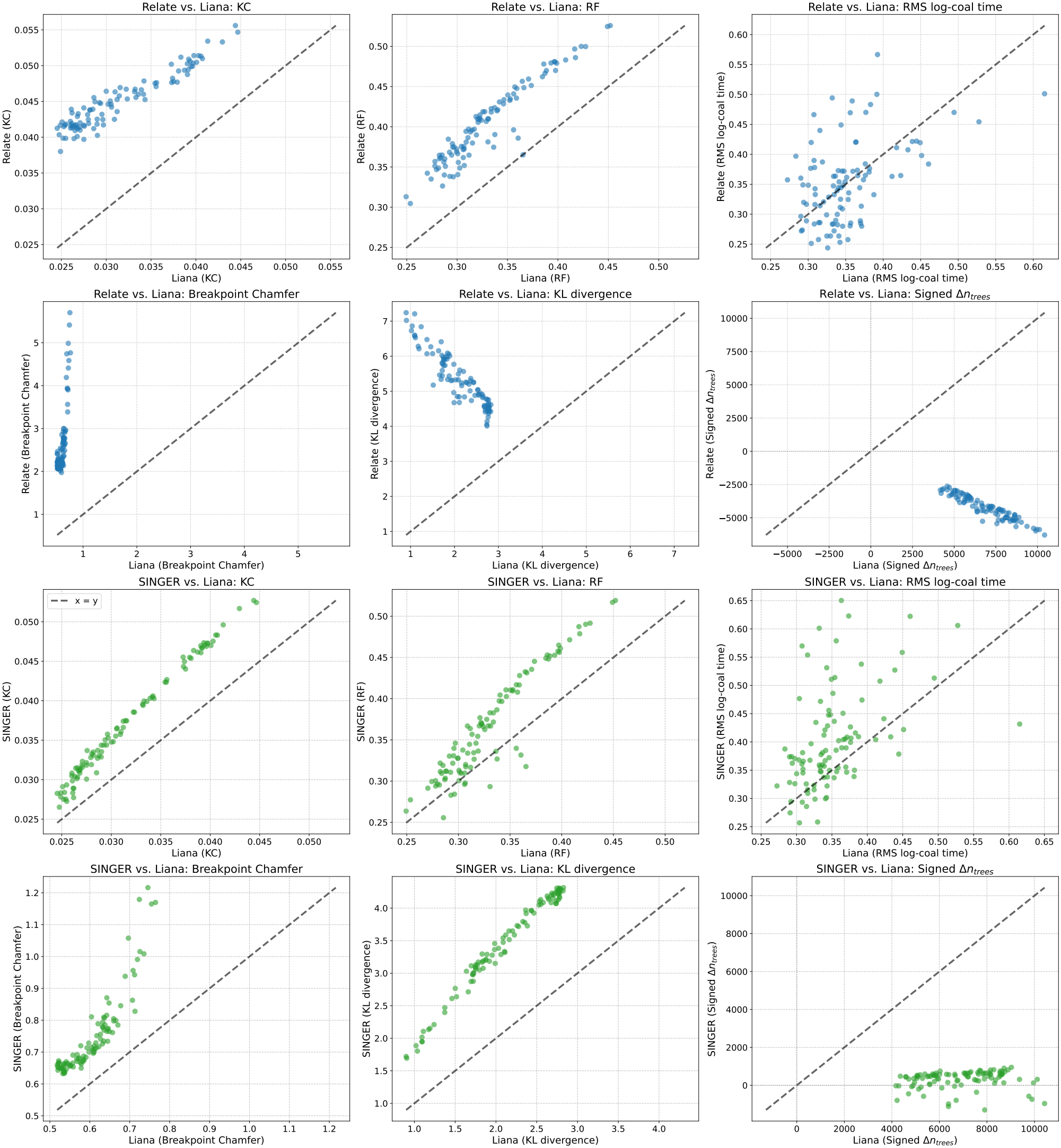
Comparison between our method and Relate and SINGER over 100 2.5 Mb replicates for *n* = 24 diploids over our neutral prior with Chebyshev population size curves.

**Supplementary Figure 3:**
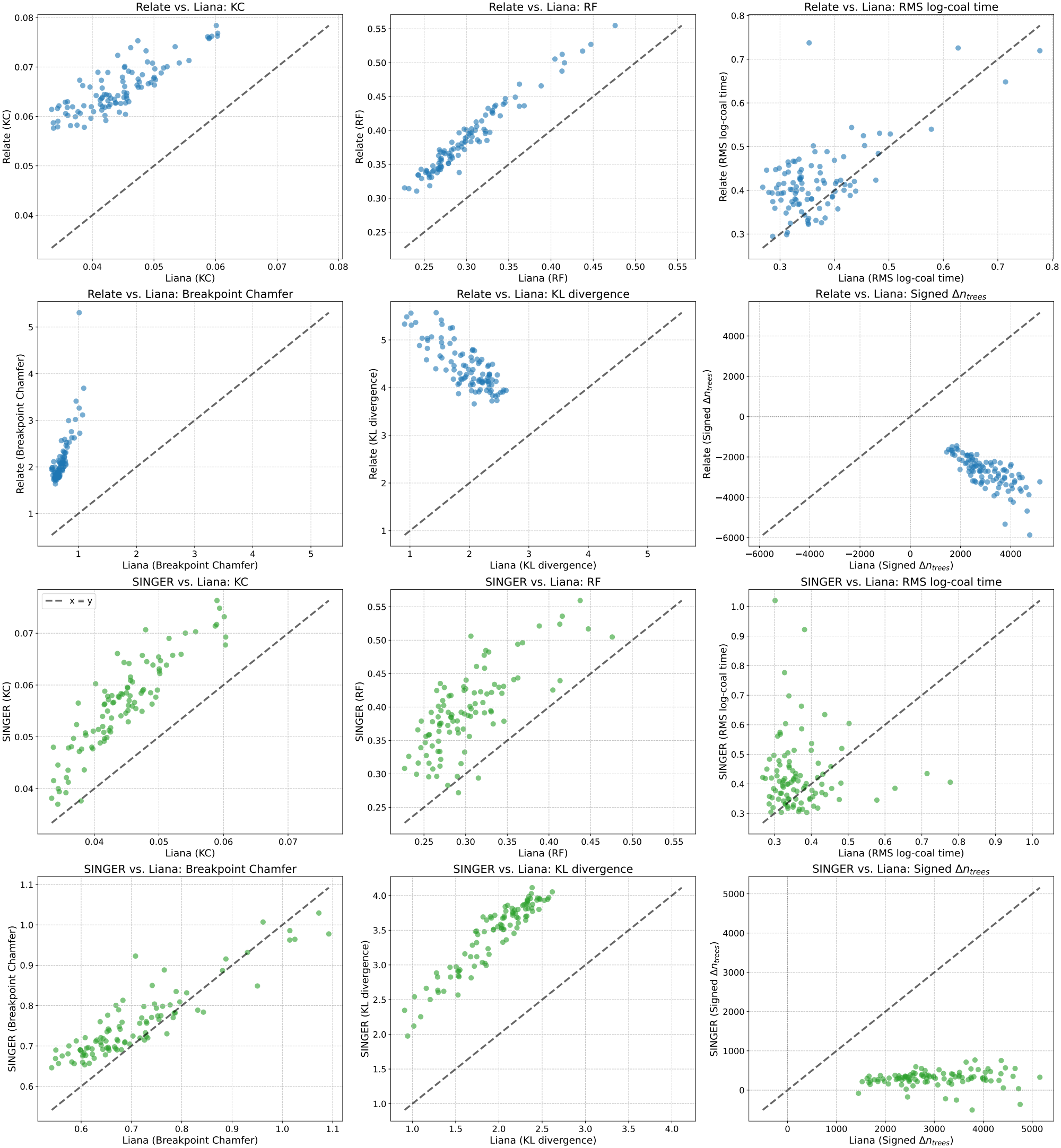
Comparison between our method and Relate and SINGER over 100 2.5 Mb replicates from our migration scenario involving constant uni-directional migration from one population to the other. As in training, we take 8 diploids from each population for a given replicate.

